# Combining signaling models with sequencing data enables the prediction of variant/cell type-specific IL-2 responses

**DOI:** 10.64898/2026.12.23.776309

**Authors:** Quim Martí-Baena, Matilde d’Angelo, Jordi Garcia-Ojalvo, Luis Serrano

## Abstract

Recombinant interleukin-2 is an approved cancer immunotherapy drug that can target tumor cells by stimulating NK and CD8^+^ T cells. However, the clinical use of IL-2 has been limited by complex adverse effects and a short half-life. Systematic prediction of IL-2 responses may help develop treatments that exploit its immunomodulatory effects. Here, we integrated RNA-seq data into an ODE-based signaling model to systematically predict IL-2 responses and validated it across different cell types and states, based on both *in vitro* dose-response studies and *in vivo* transcriptomic assays. Using RNA-seq data from the tumor microenvironment of metastatic melanoma, our model qualitatively reproduced the phase 3 trial results of the IL-2-based drug NKTR-214, showing regulatory T cell proliferation with limited CD8^+^ T cell activation. Finally, our model identified enhanced IL-2RG binding as a potential strategy to increase immune-effector cell activation. Guided by these predictions, we used FoldX to design novel IL-2 point mutants and experimentally validated their improved selectivity using reporter cell lines expressing different IL-2 receptors. Together, these results demonstrate how combining mechanistic models with deep sequencing data can provide a framework for *in silico* screening of novel cytokine therapies.

## Introduction

Cytokines are small, secreted signaling molecules that coordinate immune responses. They bind multiple surface receptors on target cells and activate intracellular signaling pathways that regulate different transcriptional programs^1,2^. Because cytokine signaling pathways are dysregulated in diseases such as inflammatory bowel disease and cancer, cytokines are promising targets for novel immunotherapies^3,4^. However, unfavorable pharmacokinetics and/or a mix of off-target and pleiotropic effects can hinder their clinical use. For example, although recombinant interleukin-2 (IL-2) was the first FDA-approved immunotherapy for metastatic melanoma because of its stimulatory effect on NK and CD8^+^ T cells^1,5^, its use has been limited by a short half-life and off-target effects^6^. Because cytokine receptor abundances vary across cell types, modifying receptor-binding affinities can improve cytokine specificity towards selected target cells based on their receptor levels^2,7^. However, limited data on receptor expression and the small number of cell types that can be feasibly assayed provide only a partial picture of the effects of novel cytokine variants.

Another potential challenge in using interleukin-2 in the clinic is its pleiotropy. For example, IL-2 generates both immune tolerance at low doses through the expansion of T regulatory cells (Tregs), and immune activation at high doses via the proliferation of NK, CD4^+^, and CD8^+^ T cells^1,5^. To generate pleiotropic responses, IL-2 binds to three different surface receptors: IL-2RA (CD25), IL-2RB (CD122), and IL-2RG (CD132) (Fig. 1A)^1,8^. IL-2 creates either quaternary complexes (IL-2+IL-2RA+IL-2RB+IL-2RG) by binding first to the high-affinity IL-2RA in IL2RA^+^ cells (Tregs) or trimeric complexes (IL-2+IL-2RB+IL-2RG) by binding first to the medium-affinity IL-2RB in IL2RA^−^ cells (CD8^+^ T cells)^1,4,9^. Both IL-2 trimeric and quaternary complexes activate the JAK-STAT, PI3K-AKT, and MAPK pathways^1,10^. Among these downstream signaling pathways, the JAK-STAT pathway mediates STAT5 activation, the main transcription factor involved in IL-2 signaling. Finally, phosphorylated STAT5 (pSTAT5) modulates the expression of IL-2-inducible genes, contributing to effects such as IL-17 silencing in Th17 cells (Fig. 1A)^8,11^.

**Figure 1:**
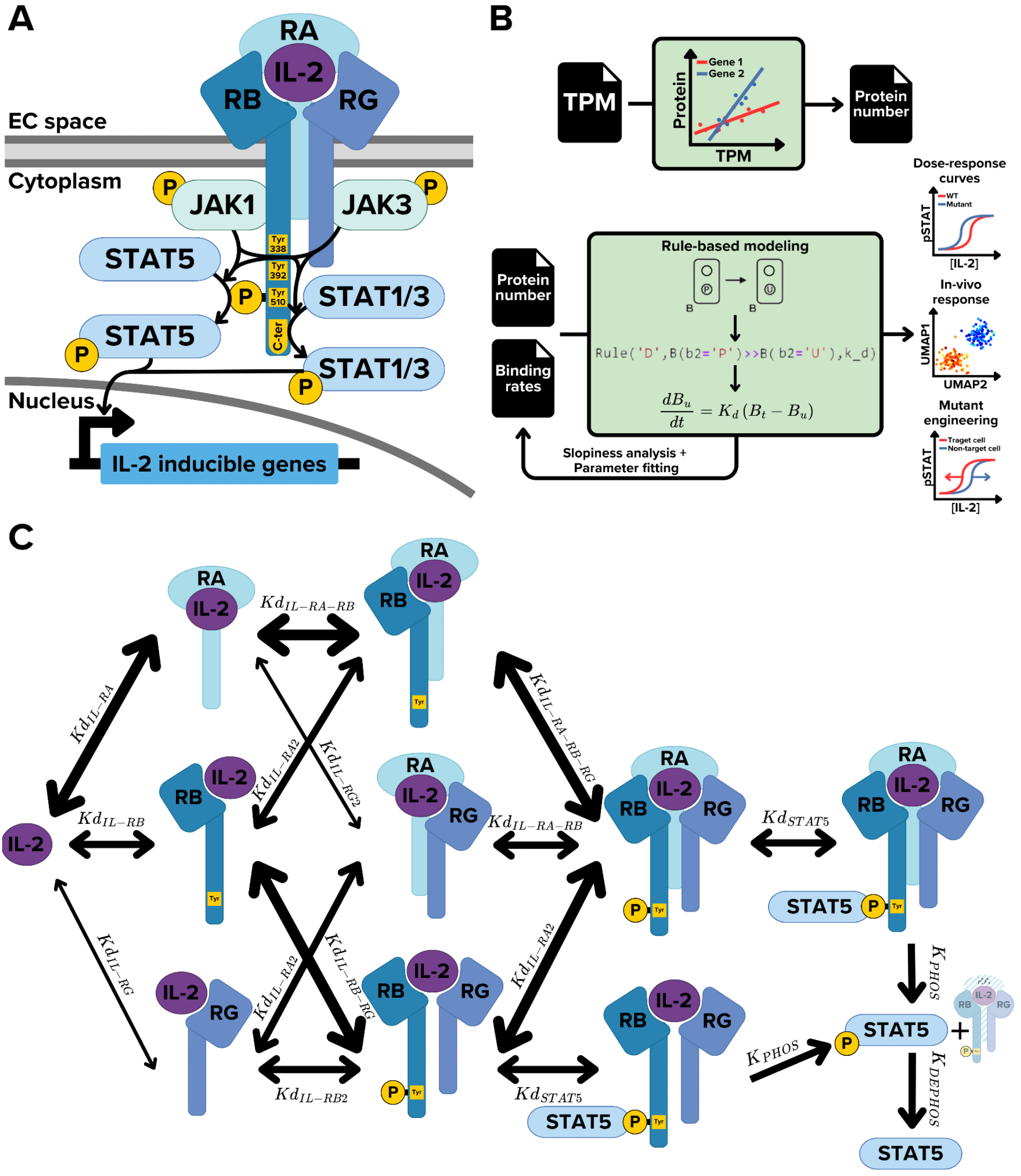
The IL-2 signaling pathway and our modeling scheme. **(A)** IL-2 signaling pathway: IL-2 binds to three different surface receptors (IL-2RA, IL-2RB, and IL-2RG), allowing the transphosphorylation of the receptor-associated JAK kinases. In turn, these kinases phosphorylate three tyrosine residues on IL-2RB, enabling STAT5 binding and phosphorylation. Finally, pSTAT5 dimers migrate to the nucleus to act on the expression of IL-2-inducible genes. **(B)** Flow chart for our IL-2 signaling model: Transcriptomics data (TPM, transcripts per million) are converted to protein abundance using gene-specific linear models. We use these data as initial conditions to simulate our rule-based IL-2 pathway model across many cell types, enabling a wide range of downstream analyses. **(C)** Interaction network for the rule-based IL-2 pathway model: Our model makes no assumptions about the receptor’s binding order to IL-2, as only the binding rates determine which complexes are most abundant. To display this effect, interaction strength is proportional to the arrow’s thickness.

After the discovery of IL-2’s proliferative effect on T cells, several IL-2 variants were engineered for cancer immunotherapy (NKTR-214, THOR-707, MDNA11, ALKS 4230) and autoimmune diseases (NKTR-358)^3,4,12–14^. For example, Bempegaldesleukin (BEMPEG, NKTR-214) is an IL-2 homolog fused to six releasable polyethylene glycols (PEGs), which extends IL-2’s half-life by enabling a slow release of functional IL-2 variants^15^. However, in a phase III clinical trial in metastatic melanoma, a combination therapy of BEMPEG and the anti-PD-1 drug nivolumab (NIVO) achieved a lower response than a control monotherapy of NIVO, with induction of Tregs being noted in the later stages of the combination treatment^16–18^. Despite the many newly developed IL-2 mutants, BEMPEG is the only IL-2-based therapy that has completed phase III clinical trials. However, because of poor results in its phase III clinical trials, further studies using BEMPEG have been discontinued^19,20^. All in all, although there is a great variety of cytokine variants, there are still gaps in the understanding and prediction of signaling responses that prevent the development of novel treatments.

Given the complexity of cell-specific responses to cytokines, computational models^21^ may be the key to accelerating the design of new cytokine-based treatments. Such models will allow us to link existing knowledge of the molecular mechanisms underlying cytokine signaling with observed cellular responses and predict cell-type-specific responses to engineered cytokine variants. In particular, IL-2 may be a good modeling candidate, as extensive data are available on receptor expression and cell type/mutant dose-response curves, allowing extensive training and testing of mathematical models^3,12–14,22^. In this context, IL-2 signaling models have already been developed, with recent work predicting responses to IL-2 and IL-15 across different types of peripheral blood mononuclear cells (PBMC)^22–25^. Even though previous models shed light on the behavior of IL-2, their predictive capabilities are limited by either the model complexity or by the absence of a cell-type-resolved estimation of IL-2 receptor counts. This narrows the models’ scope to certain experimental assays in a limited number of cell types, reducing their potential use in developing new cytokine-based therapies.

To address these limitations, we integrated RNA sequencing (RNA-seq) data into an IL-2 signaling mechanistic model that captures all possible interactions between IL-2, its surface receptors, and STAT5 (Fig. 1B). Using RNA-to-protein linear models specific to each gene involved in the IL-2 pathway, we estimated the number of receptors/STAT proteins per cell type. Thus, our approach expands previous modeling efforts by allowing the assessment not only of *in vitro* assays across multiple cell types, but also of the *in vivo* transcriptomic response to IL-2 in mice. The model also allowed us to study the *in vivo* effects of NKTR-214, a novel IL-2-based therapy for metastatic melanoma. Finally, we used a model-based optimization of IL-2 receptor binding, together with FoldX-guided protein engineering, to design novel IL-2 mutants predicted to improve immune-effector cell activation. These novel point mutants were experimentally validated in reporter cell lines expressing different IL-2 receptor complexes. Given the ubiquity of RNA-seq data, this work provides a framework for a comprehensive *in silico* screening of novel cytokine therapies by combining mechanistic models with deep sequencing data.

## Results

### A mechanistic model of IL-2 signaling

To simulate how individual binding events lead to cell-specific IL-2 responses, we developed a mechanistic model that captures the main reactions in the IL-2 signaling pathway, from IL-2 binding to its surface receptors to STAT5 phosphorylation (Fig. 1C). Our IL-2 signaling model does not impose a fixed receptor-binding order. All receptor/IL-2 complexes are allowed, with their relative abundance determined by binding strength. For example, during the first binding step, IL-2 is expected to engage more frequently with IL-2RA than with IL-2RB or IL-2RG, because IL-2RA has the strongest binding to free IL-2 (Fig. 1C). Our model also includes cooperative receptor binding, recognizing that the presence of one receptor subunit alters the recruitment of another. For example, the binding of IL-2RB to the IL-2+IL-2RA complex (*Kd*_*IL*−*RA*−*RB*_) is stronger than the binding of IL-2RB to free IL-2 (*Kd* _*IL*−*RB*_) (Fig. 1C). Signaling-competent complexes were defined as those containing at least IL-2RB and IL-2RG, which can then recruit STAT5 and induce its phosphorylation and release. Finally, phosphorylated STAT5 is dephosphorylated at a constant rate (*K* _*DEPHOS*_).

Therefore, our model can predict the number of phosphorylated STAT5 molecules (pSTAT5) in a cell given an extracellular IL-2 concentration, cell-specific expression values for IL-2 receptors/STAT5, and IL-2-variant-specific binding rates (Fig. 1B). The model reactions, ordinary differential equations (ODEs), parameter definitions, and values are provided in Fig. 1C, Supplementary Eq. 1-11, and Supplementary Tab. 1,2.

### Gene-specific linear models estimate protein copy numbers from RNA sequencing data

The differential cytokine responses across cell types are thought to be driven by distinct receptor and STAT expression^2^. To simulate the response in a specific cell type, our mechanistic models require the receptor/STAT5 copy numbers per cell. However, absolute protein quantification data are scarce, which severely limits the scope of an IL-2 signaling model.

To bypass this limitation, we developed 5 gene-specific linear regression models (IL-2RA, IL-2RB, IL-2RG, STAT5A, and STAT5B) that predict the corresponding number of proteins per cell from RNA sequencing data (Supplementary Tab. 3). To train these statistical models, we combined published bulk transcriptomic and proteomic measurements from human immune cell types and tissue samples. These gene-specific regression models adapted to each gene’s translational efficiency, yielding a low mean absolute error (*MAE*) on the training set (Fig. 2A). To assess the predictive performance of the linear regression models, we performed 100 random train-validation splits, withholding three cell types per gene, and evaluated generalization using an independent test dataset.

**Figure 2:**
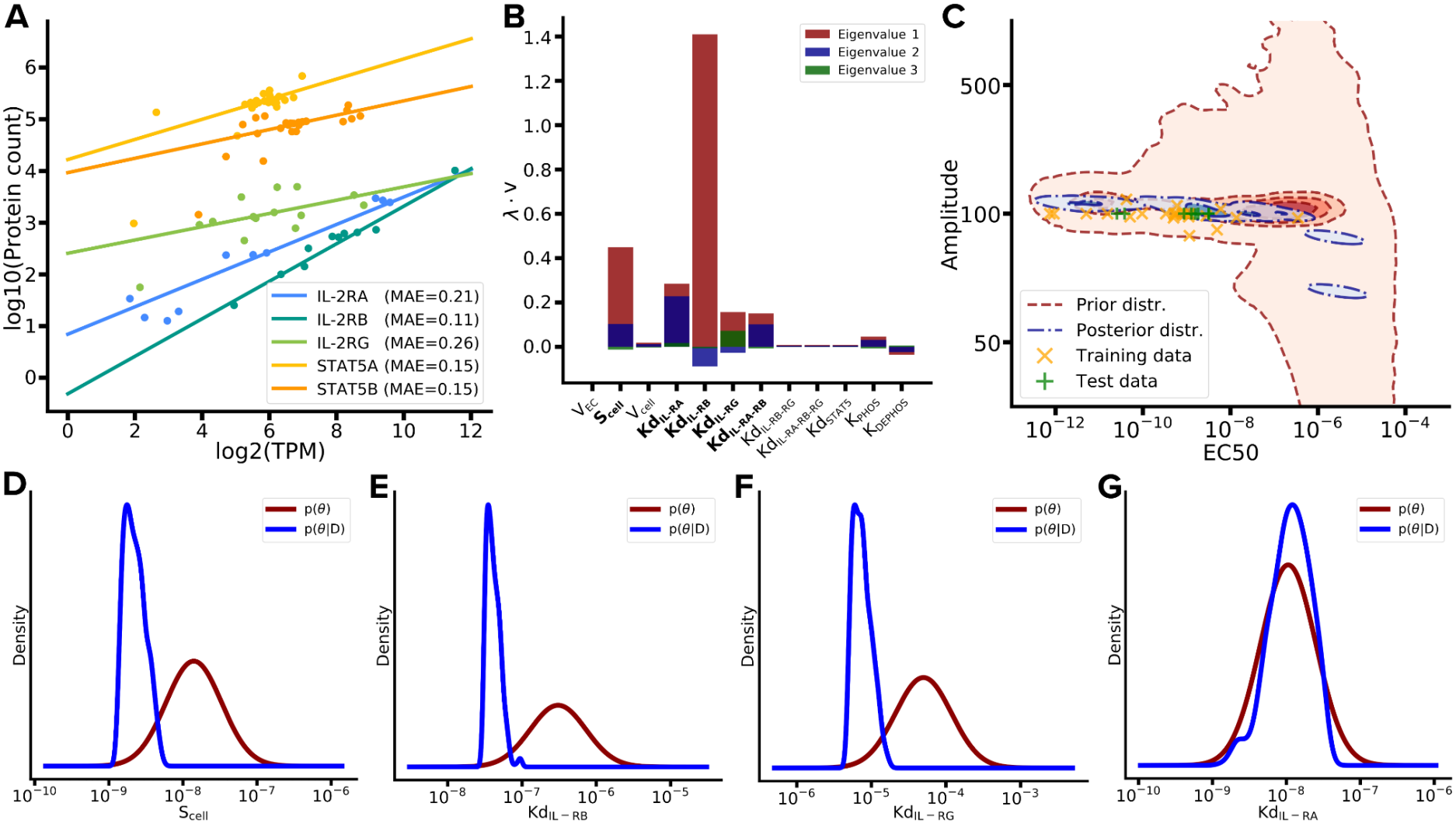
Fitting of the RNA-to-protein linear models and the IL-2 signaling model. **(A)** Gene-specific linear models predict the number of proteins per cell of a gene given its level of messenger RNA molecules. RNA abundance is measured in transcripts per million (TPM) whereas protein abundance is measured in protein counts per cell (Mean absolute error, MAE (log10 protein count): IL-2RA=0.21, IL-2RB=0.11, IL-2RG=0.26, STAT5A=0.15, STAT5B=0.15; Pearson correlation coefficient, PCC: IL-2RA=0.97, IL-2RB=0.98, IL-2RG=0.70, STAT5A=0.80, STAT5B=0.71; Number of samples: IL-2RA=12, IL-2RB=17, IL-2RG=14, STAT5A=29, STAT5B=29). **(B)** Eigenvalue-weighted directions of the top 3 eigenvectors with higher eigenvalues of the Hessian matrix of the model’s sensitivity analysis. Higher absolute values indicate a stronger influence of the parameter on the model’s response. **(C)** Two-dimensional distribution of the amplitude and EC50 of dose-response curves given the prior and posterior distribution of parameters. **(D-G)** ABC-SMC-derived prior and posterior distributions of the parameters for WT IL-2: (D) cell surface (*S* _*cell*_, *m*^2^), (E) binding of free IL-2 to IL-2RB (*Kd*_*IL*−*RB*_, *M*), (F) binding of free IL-2 to IL-2RG (*Kd* _*IL*−*RG*_, *M*), and (G) binding of free IL-2 to IL-2RA (*Kd*_*IL*−*RA*_, *M*) .

Compared with training data, prediction errors increased 1.3-fold in the validation set and 2.4-fold in the test set (Supplementary Fig. 1). However, these increased errors may reflect experimental differences between datasets rather than model limitations, as correlations between measured and predicted protein counts remained stable. These results suggest that integrating gene-specific RNA-to-protein linear models with mechanistic signaling models could enable high-throughput predictions of cell-type-specific responses despite limited proteomic data.

### Sensitivity analysis and Bayesian inference reveal critical parameter combinations

To identify the parameters that most strongly influence predictions from the IL-2 signaling model, we performed a sensitivity analysis^26^ using a literature-curated training dataset of pSTAT5 dose-response curves across different immune cell types and IL-2 variants^3,4,13,14,22^. This analysis returns a set of parameter combinations, represented as eigenvectors, ranked by their contribution to the model response through their eigenvalues (see Methods for a more detailed explanation).

The sensitivity analysis identified the binding of free IL-2 to its three surface receptors (*Kd* _*IL*−*RA*_, *Kd* _*IL*−*RB*_, *Kd* _*IL*−*RG*_), the cell’s surface (*S*_*cell*_ ), and the binding of IL-2RB to the IL-2+IL-2RA complex (*Kd* _*IL*−*RA*−*RB*_) as the main contributors to the model response (Fig. 2B, in bold). In contrast, STAT5-related parameters and IL-2RG recruitment to receptor-bound complexes had little influence on model predictions.

These results helped simplify the model and guide parameter fitting. Given their low sensitivity and fast dynamics, STAT5-related reactions were approximated using a quasi-steady-state assumption (Fig. 2B, Supplementary Eq. 12-18). At the same time, parameter inference of WT IL-2 was centered on the binding of free IL-2 to its three surface receptors (*Kd*_*IL*−*RA*_, *Kd* _*IL*−*RB*_, *Kd* _*IL*−*RG*_) and the cell’s surface (*S*_*cell*_ ), including the binding of IL-2RB to the IL-2+IL-2RA complex (*Kd*_*IL*−*RA*−*RB*_ ) for variants with reduced binding to IL-2RB.

Parameter inference was done using Approximate Bayesian Computation - Sequential Monte Carlo (ABC-SMC). ABC-SMC allows us to obtain parameter distributions that are constrained by literature-derived priors and the training dataset of pSTAT5 dose-response curves (see Methods for a more detailed explanation). To evaluate the effect of parameter inference, we simulated the model using parameter values sampled from the prior and posterior distributions and compared the predicted dose-response curves with the experimental training and test datasets (Fig. 2C). We focused this analysis on the concentration required to reach 50% of the maximum response (*EC*50) and the amplitude of the response (*AMP*). After parameter inference, both metrics clustered more closely around the experimental values in the training and test datasets of dose-response curves (Fig. 2C). At the same time, nearly all parameters showed narrow, unimodal posterior distributions, with peaks approximately one order of magnitude below literature estimates (Fig. 2D,E, Supplementary Fig. 2A-F). The main exception was the WT IL-2 binding to IL-2RA, for which the posterior remained close to the prior (Fig. 2G). This difference may arise from additional intracellular binding interactions involving IL-2RB and IL-2RG, but not IL-2RA, which are not captured by experimental measurements of receptor binding affinities (see Discussion).

### Prediction of in vitro IL-2 responses across cells and variants

Using the inferred parameter values, we numerically simulated our IL-2 signaling model to its steady state. This allowed us to predict pSTAT5 dose-response curves across different immune cell types and IL-2 variants. To remain consistent with the original datasets, we normalized model-simulated pSTAT5 responses, expressed as molecules per cell, to the maximum WT IL-2 response in each cell type. Model performance was then quantified using the mean absolute error (*MAE*) of the log10-transformed half-maximal effective Molar concentration (*EC*50) and the amplitude (*AMP*) of the dose-response curves as a percentage of the maximum WT response. By adjusting the model parameters to reflect each variant’s binding mutations (Supplementary Tab. 2), our model reproduced variant- and cell type-specific IL-2 responses in the training dataset, with low errors in the EC50 and amplitude (Fig. 3A-C and Supplementary Fig. 3). In a test dataset of WT IL-2 responses, our model maintained a similar performance, with no statistically significant differences in the prediction errors when compared with the training data (see statistical comparisons in Supplementary Fig. 4A,B and dose-response curves in Fig. 3D-F and Supplementary Fig. 5). Furthermore, prediction errors in both datasets were within the range of experimental EC50 variability observed across measurements within the same condition (Supplementary Fig. 6). Our model distinguished WT IL-2 signaling in Tregs (dominated by IL-2RA) and NK and CD8^+^ T cells (dominated by IL-2RB), with the latter ones having a significantly higher EC50 (see red lines in Fig. 3A,B and Supplementary Fig. 3 and red symbols in Fig. 3C, indicating WT responses). Our model also reproduced the effect of IL-2 variants with altered receptor-binding affinities such as IL-2RA binding knockouts (MDNA11, ALKS4230) (Fig. 3B and Supplementary Fig. 3B-G), variants with decreased binding to IL-2RA and IL-2RB (NKTR-358, THOR-707) (Fig. 3A and Supplementary Fig. 3A,H,I), and mutants with increased binding to IL-2RB (MDNA11) (Supplementary Fig. 3B-D). Although some individual conditions showed larger prediction errors, such as MDNA11 in naïve CD8^+^ T cells and ALKS4230 in CD8^+^ T cells, we observed no significant differences in performance across cell types or IL-2 variants (Supplementary Fig. 4C-F). Overall, results in the dose-response datasets show that our model can reproduce the effects of IL-2 variants with distinct receptor-binding kinetics across different cell types.

**Figure 3:**
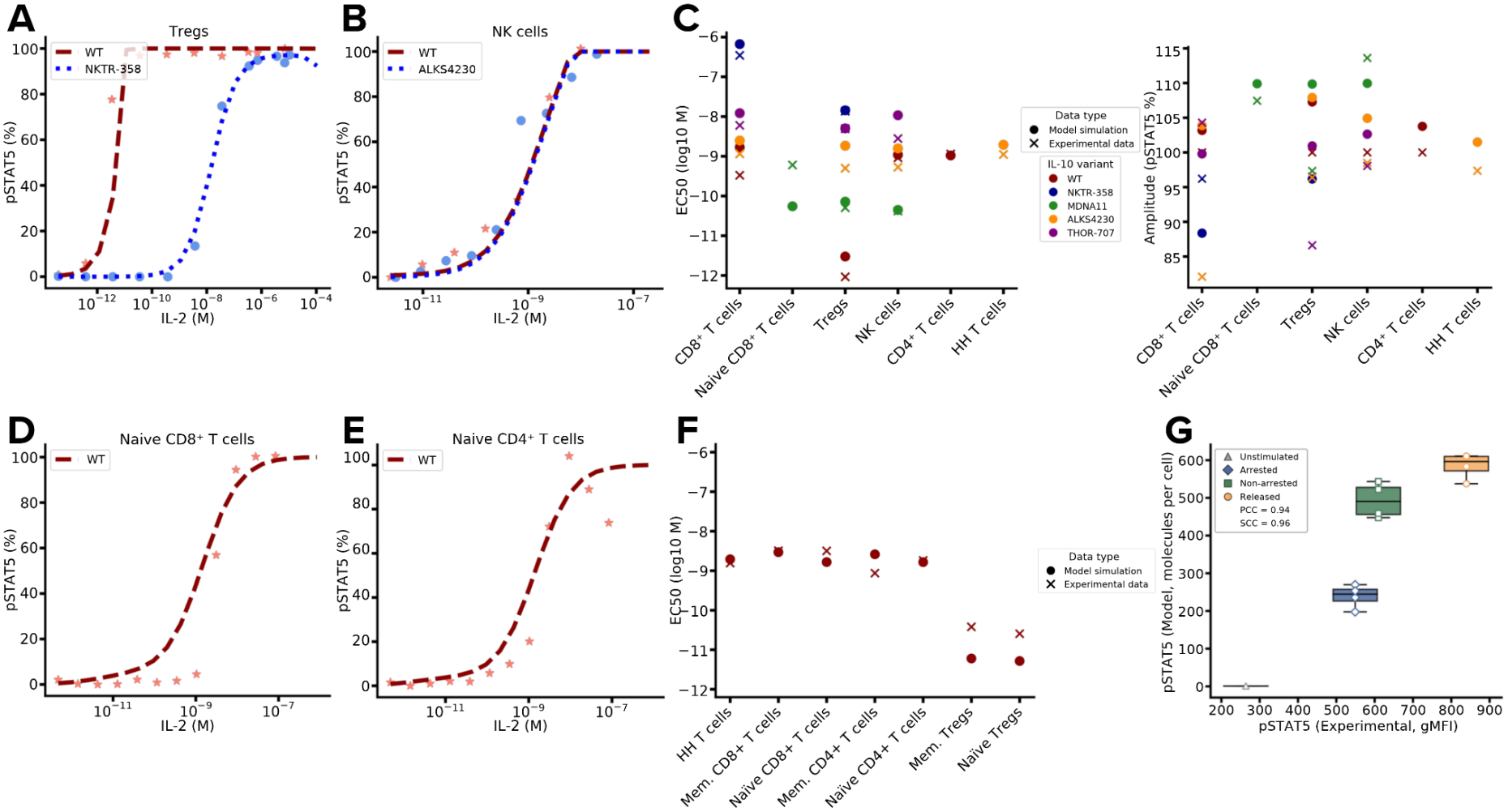
Prediction of in vitro responses in different cell types and IL-2 mutants. **(A**,**B)** Dose-response curves of WT IL-2 and the NKTR-358 and ALKS4230 mutants from the training dataset in (A) Tregs and (B) NK cells. **(C)** EC50s (left) and amplitudes (AMP, right) among dose-response curves of cells and variants of the training dataset (Mean absolute error: MAE_EC50_ (log10(M)) = 0.34, MAE_AMP_ (%pSTAT5) = 6.58). **(D**,**E)** Dose-response curves of WT IL-2 from the test dataset in naïve (D) CD8^+^ and (E) CD4^+^ T cells. **(F)** EC50s among dose-response curves of cells and variants of the test dataset (MAE_EC50_ = 0.31). Since WT responses were normalized to their maximum, model performance in the test data was evaluated only for EC50, not amplitude. **(G)** Correlation between model-predicted pSTAT5 abundance and experimentally measured pSTAT5 geometric mean fluorescence intensity (gMFI) across unstimulated, hydroxyurea-arrested, non-arrested, and released mouse CD8^+^ T cell states. The legend shows the Pearson correlation coefficient (PCC), *p* = 4. 55·10^−8^, and Spearman correlation coefficient (SCC), *p* = 5. 51·10^−9^. IL-2 concentrations and EC50s are shown in moles per liter (M).

Given that the dose-response datasets were normalized to the maximum WT response within each cell type, we next evaluated whether the model could predict differences in WT IL-2 signaling across cellular states with distinct expression profiles. To do this, we evaluated differential IL-2 responses among unstimulated, non-arrested, hydroxyurea-arrested, and released mouse CD8^+^ T cells^27^. Because IL-2 signaling in this system is driven by endogenous autocrine production, each cell state was simulated using its corresponding IL-2 concentration measured in the culture supernatant and its IL-2 receptor/STAT5 estimations from bulk RNA-seq data^27^. Overall, our pSTAT5 model simulations strongly correlated with experimentally measured pSTAT5 levels across the 4 assayed CD8^+^ T cell states (Fig. 3G).

Importantly, these predictions were obtained under conditions different from those used to train the model, which consisted of WT-normalized human IL-2 dose-response curves. In contrast, here we predicted absolute IL-2 responses across various mouse CD8^+^ T cell states with different IL-2 concentrations and receptor/STAT5 expression levels. Furthermore, we estimated these protein abundances using our gene-specific linear models, further supporting their use to define cell-type-specific initial conditions for our IL-2 signaling model. These results show that our methodology can generalize beyond its training conditions, capturing differences in IL-2 signaling across different receptor expression patterns, IL-2 concentrations, and binding rates, even when applied across species.

### Prediction of in vivo IL-2 transcriptomic responses

In the previous section, we demonstrated that our IL-2 signaling model, trained on human *in vitro* dose-response data, could also predict pSTAT5 responses in mouse cells. However, these predictions were still evaluated using *in vitro* measurements. Next, we investigated whether our model could also capture IL-2 signaling responses *in vivo*. STAT5 phosphorylation is the first step towards a gene regulatory response that shapes the downstream effects of IL-2 signaling among immune cell types^1^. Therefore, since STAT5 is the main transcription factor activated by IL-2, pSTAT5 responses are expected to reflect IL-2-induced changes in gene expression.

By using Cui’s et al.’s^2^ estimates of the magnitude of the IL-2-induced transcriptomic response, we correlated these with the upstream model-simulated pSTAT5 levels across 15 immune cell types from mouse lymph nodes (Fig. 4A). Despite being trained on human pSTAT5 *in vitro* dose-response curves, the model showed a strong correlation with the *in vivo* IL-2-induced changes in gene expression among mouse immune cells. This suggests that our mechanistic IL-2 model not only can be used to predict *in vitro* cell-type-specific responses, but also can provide insights into IL-2 signaling *in vivo*, potentially supporting a model-driven analysis of IL-2-based therapies.

**Figure 4:**
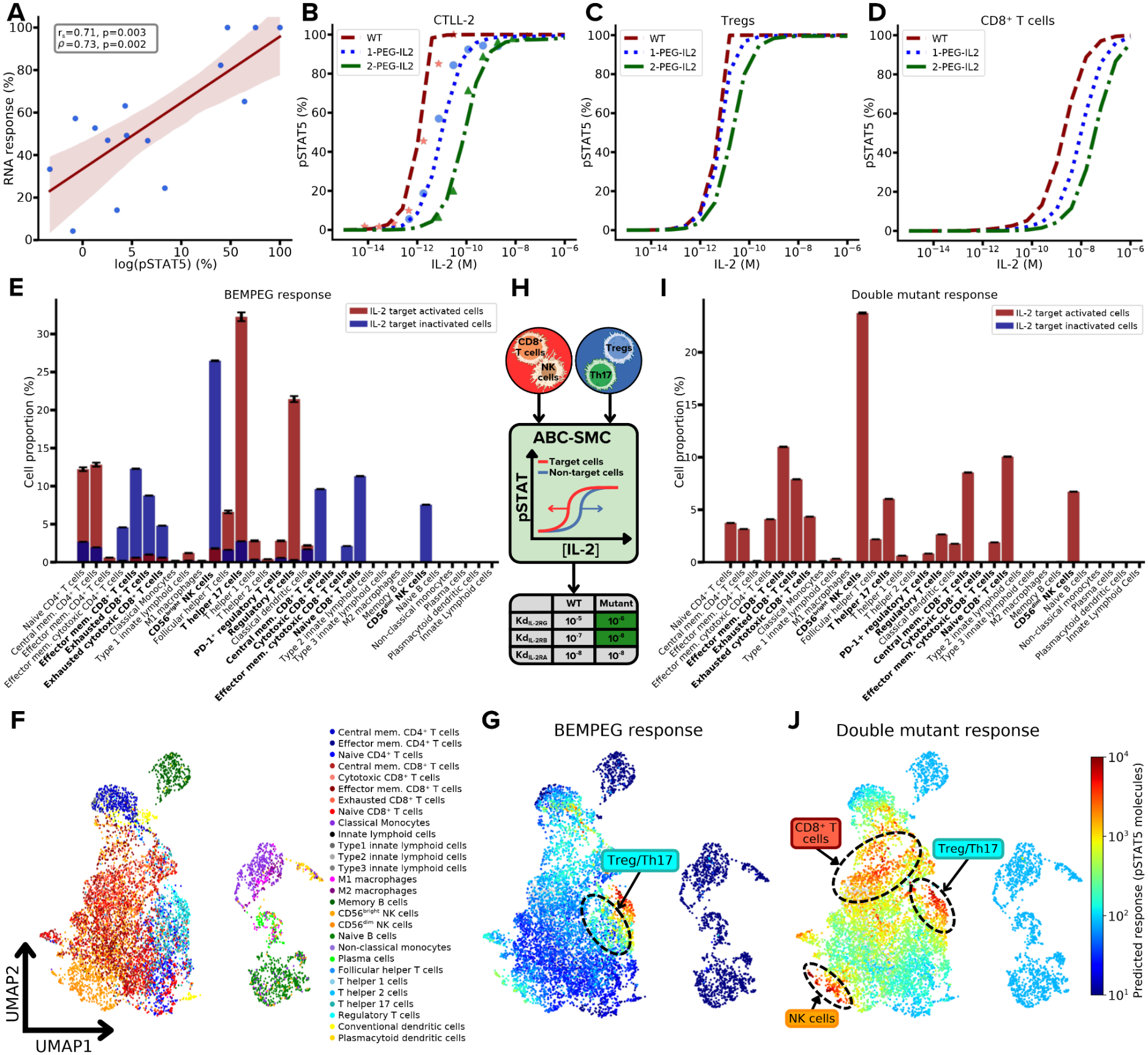
Simulation of in vivo IL-2 response in mouse lymph nodes and TME of human metastatic melanoma. **(A)** Scatter plot of the model-simulated pSTAT5 in different immune cell types and the magnitude of the *in vivo* IL-2 transcriptomic response in mice. **(B-D)** Prediction of *in vitro* dose-response curves of BEMPEG variants (1-PEG-IL2 and 2-PEG-IL2) in (B) CTLL-2 mouse T cell line and human (C) Tregs and (D) CD8^+^ T cells. **(E**,**I)** Model simulation of the effect of IL-2-based therapies in metastatic melanoma using our harmonized scRNA-seq dataset of the TME. Proportion of cells in the IL-2 target cell types that are predicted to be activated or remain inactivated by (E) BEMPEG therapy and (I) our proposed mutant. Whiskers represent 95% confidence intervals estimated by subsampling the IL-2 target cell population. Important cell types are shown in bold letters. **(F**,**G**,**J)** UMAP projection of our harmonized scRNA-seq dataset on the TME of metastatic melanoma from 51 patients showing (F) the different immune cell types and model-predicted IL-2 pathway activation (pSTAT5 molecules per cell) for (G) BEMPEG therapy and (J) our proposed mutant. **(H)** Scheme on how model-directed IL-2 mutant design works. Optimal binding rates are identified via ABC-SMC to bias IL-2 towards a selected group of target cell types while minimizing signaling in a selected group of non-target cell types. IL-2 concentrations are shown in moles per liter (M).

### In silico analysis of IL-2-based therapies for metastatic melanoma

Given IL-2’s ability to expand immune-stimulating cell types like CD8^+^ T cells, many IL-2 variants have been clinically tested to treat metastatic tumors^6,28^. To assess how our model could help evaluate these existing IL-2-based therapies, we investigated NKTR-214 (Bempegaldesleukin, BEMPEG), an IL-2 variant tested in phase III clinical trials for metastatic melanoma^6,18,29^. BEMPEG is composed of an IL-2 fused to six releasable polyethylene glycol (PEG) chains, which gradually release, generating signaling-active variants with one or two PEGs (1-PEG-IL2 and 2-PEG-IL2). This gradual release provides a more sustained IL-2 exposure, allowing a better dosing regime^12^.

Because PEGylations block receptor-binding sites, BEMPEG variants (1-PEG-IL2 and 2-PEG-IL2) bind less to IL-2RA and IL-2RB than WT IL-2, affecting their cell type selectivity. To study this using our model, we first inferred their variant-specific receptor-binding parameters (*Kd* _*IL*−*RA*_, *Kd* _*IL*−*RB*_, *Kd*_*IL*−*RA*−*RB*_) using ABC-SMC and *in vitro* dose-response curves in the murine CTLL-2 cell line (Supplementary Fig. 2G-J)^15^. Our model reproduced the experimental responses in CTLL-2 cells (Fig. 4B), allowing us to predict IL-2 signaling in human Tregs and CD8^+^ T cells, for which experimental data were unavailable (Fig. 4C,D). These predictions showed no clear targeting of CD8^+^ T cells over Tregs, as both variants increased the EC50 in each cell type when compared with WT IL-2. This result contrasts with pre-clinical studies^12^ suggesting that BEMPEG preferentially targets IL-2RB/IL-2RG-expressing CD8^+^ T cells over IL-2RA/IL-2RB/IL-2RG-expressing Tregs, but it is more consistent with the proliferation of Tregs observed in phase III clinical trials^18,30^.

Given that our model can predict *in vivo* IL-2 responses in mice (Fig. 4A), we extended our analysis of BEMPEG to simulate its *in vivo* response in the tumor microenvironment (TME) of metastatic melanoma. To do so, we retrieved two single-cell RNA-seq datasets from 19 and 32 patients^31,32^, harmonized them using scGen, and reannotated them with sc-ImmuCC (Supplementary Fig. 7)^33,34^. Using the experimentally measured BEMPEG concentration in the tumor in a pre-clinical study and RNA-seq-derived estimates of receptor/STAT abundances, we were able to simulate pSTAT5 responses to 1-PEG-IL2 and 2-PEG-IL2 across individual immune cells^12,15,18^. By classifying cells with sufficient IL-2 receptor expression as activated or not activated by IL-2 based on their model-predicted pSTAT5 response, we examined the proportions of these two cell populations (Fig. 4E). Our model predicted that BEMPEG variants mainly targeted more protumorigenic cell types such as Th17 and Tregs, including the highly immunosuppressive PD-1^+^ Tregs (Fig. 4E, in bold). Instead, CD8^+^ T cells, NK cells, and other antitumorigenic cell types remained mostly inactivated (Fig. 4E, in bold). A similar pattern can be observed in the UMAP (Uniform manifold approximation and projection) projection of BEMPEG’s response, where clusters of regulatory T cells and Th17 (Fig. 4F) significantly phosphorylated STAT5 (Fig. 4G) more than other cell types. Furthermore, these predictions remained consistent when varying the BEMPEG concentration by 10-fold (Supplementary Fig. 8).

Overall, our results suggest that BEMPEG could preferentially activate immunosuppressive rather than antitumorigenic immune cells in the metastatic melanoma TME. These predictions are consistent with the enhanced expansion of Tregs observed with the combination therapy of BEMPEG and NIVO compared with NIVO alone^18,30^. These results show that our IL-2 signaling model can provide an *in silico* assessment of *in vitro* and *in vivo* responses to novel IL-2 therapies, opening the door to a model-driven design of novel cytokine-based therapies. In the next section, we aim to advance in that direction.

### Model-guided design and experimental characterization of IL-2 variants

Having predicted that BEMPEG preferentially activates immunosuppressive Tregs in the metastatic melanoma TME, we next investigated whether our model could guide the design of IL-2 variants that preferentially activate antitumor immune cells. Treating this as a parameter estimation problem, we combined our sensitivity analysis with ABC-SMC to identify optimal binding rates to target antitumorigenic cells such as CD8^+^ cytotoxic T cells and NK cells, while avoiding more protumorigenic cells such as Tregs, PD-1^+^ Tregs, and Th17 cells (Fig. 4H).

First, the sensitivity analysis showed that binding of free IL-2 to IL-2RA, IL-2RB, and IL-2RG was essential for targeting antitumorigenic cells (Supplementary Fig. 9A). By fitting these three parameters using ABC-SMC, we found optimal parameter values that increased binding to IL-2RB and IL-2RG by around 10-fold (*Kd* _*IL*−*RB*_, *Kd*_*IL*−*RG*_) (Supplementary Fig. 9B-C). At the same time, the parameter estimation algorithm preserved IL-2RA binding (*Kd* _*IL*−*RA*_), as activated CD8^+^ T cells also express high levels of this receptor^35^.

We then simulated the response of this hypothetical mutant with 10-fold higher binding to IL-2RB and IL-2RG in the metastatic melanoma TME. By classifying cells again as either activated or not activated by IL-2, and looking at the proportions of these two cell populations, we show that the proposed double mutant significantly stimulated CD8^+^ T and NK cells, with IL-2-induced immunosuppressive cells like Tregs and Th17 representing a small fraction of the population of activated cells (Fig. 4I). As observed in the UMAP projection (Fig. 4F,J), the proposed IL-2RB/IL-2RG double mutant induced higher STAT5 phosphorylation across the whole population than BEMPEG at an equivalent concentration^12,15,18^. In addition, clusters of maximum STAT5 phosphorylation were now present not only on Tregs and Th17 cells (Fig. 4G) but also on CD8^+^ T cells and especially NK cells (Fig. 4J). These results suggest that increasing IL-2RB and IL-2RG binding could improve the selectivity of IL-2 therapies towards antitumorigenic immune cell types.

These results show that interactions between IL-2 and IL-2RB and IL-2RG need to be improved to increase the anti-tumor response of IL-2 variants. While several IL-2 mutations that increase binding to IL-2RB have already been described^14,36^, we found no reported variants with increased IL-2RG binding^6^. Therefore, we used FoldX^37^ and available IL-2-receptor complex structures (Fig. 5A)^38–40^ to design five point mutants targeting the IL-2RG binding interface on IL-2 (Supplementary Tab. 4).

**Figure 5:**
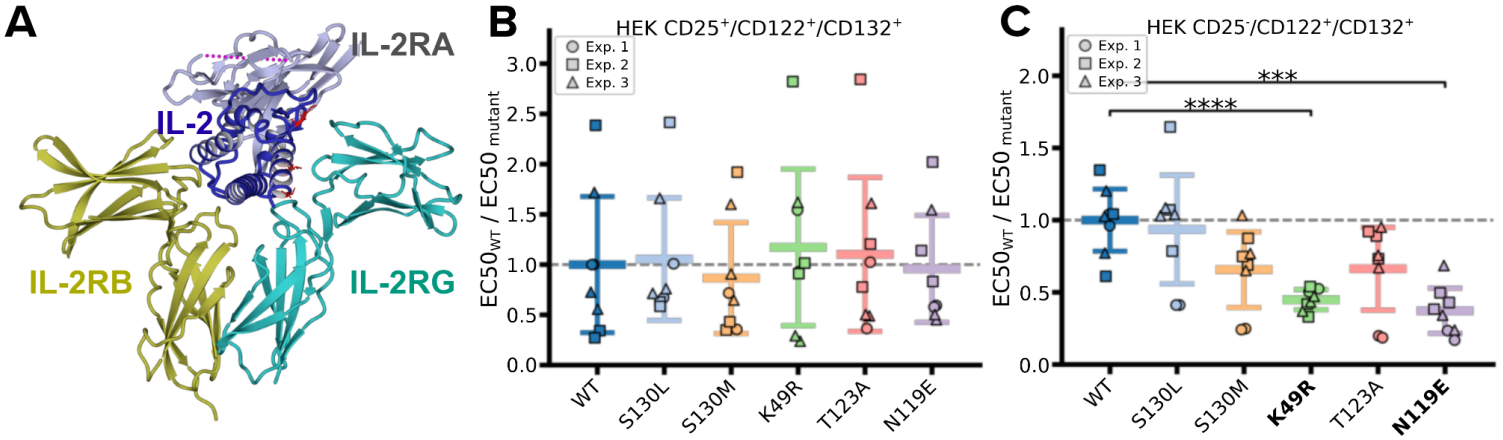
Experimental characterization of IL-2 variants targeting the IL-2RG binding interface. **(A)** Crystallized structure of the tetrameric IL-2 complex (PDB ID:2B5I). Mutated residues are highlighted in red. **(C**,**D)** Fold change in EC50 for each IL-2 mutant in relation to WT IL-2 in Hek-BlueTM reporter cells expressing the (C) trimeric high-affinity receptor (HEK CD25^+^/CD122^+^/CD132^+^) or the (D) dimeric low-affinity receptor (HEK CD25^−^/CD122^+^/CD132^+^). Data are represented with individual replicates and as mean ± SD (N = 8). No mutants showed a significant change in EC50 compared with WT in HEK cells expressing the trimeric IL-2 receptor. In HEK cells expressing the dimeric IL-2 receptor, two mutants had a statistically significant change in their EC50 with respect to WT IL-2 (K49R: p = 0.00077, N119E: p = 0.00018). Bonferroni-adjusted p-values were calculated using the SciPy implementation of the one-sided Welch’s t-test with unequal variances. EC50s were normalized to the WT to compensate for differences between the 3 experiments.

To test these variants experimentally, we expressed them in CHO (Chinese hamster ovary) cells and measured their activity in HEK-Blue™ reporter cells expressing the trimeric high-affinity receptor (HEK CD25^+^/CD122^+^/CD132^+^), such as Tregs, or the dimeric low-affinity receptor (HEK CD25^−^/CD122^+^/CD132^+^), such as CD8^+^ T cells and NK cells. By estimating the difference in EC50 between cells expressing the low-affinity and high-affinity IL-2 receptors for each IL-2 variant, we demonstrate that two of the five mutants (K49R, N119E) were significantly more biased than WT IL-2 towards cells expressing the low-affinity receptor (Fig. 5B,C, supplementary Fig. 10). Both variants reduced the EC50 by approximately half an order of magnitude in cells expressing the dimeric IL-2 receptor while maintaining WT-like EC50 values in cells expressing the trimeric receptor.

Together, these results highlight IL-2RG binding as a potential target for IL-2 variants with improved cell type selectivity that enhance the antitumorigenic effects of IL-2. The experimental characterization of K49R and N119E provides initial support for this strategy, illustrating how mechanistic modeling and structure-guided protein engineering can be combined to design novel cytokine variants.

## Discussion

Autoimmune diseases and cancers can be associated with dysregulated cytokine signaling^41,42^. However, due to their limited specificity and pleiotropy, novel cytokine-based therapies need to be developed^6^. In this study, we developed a mechanistic IL-2 signaling model that integrates RNA-seq data using linear regression models to estimate protein copy numbers, with the goal of accelerating the design of new cytokine-based treatments and optimizing their cell specificity^21,22^.

Integrating RNA-seq data into our mechanistic IL-2 signaling model allowed us to expand previous model analyses^3,12–14,22^. This methodology lets us predict dose-response curves in cell lines when only transcriptomic data are available, or simulate the tissue-wide IL-2 response using scRNA-seq data. Using single-cell data, we can consider IL-2 signaling variability both between and within cell types. We believe that integrating the complete range of responding cell populations into cytokine signaling models could facilitate the development of novel therapies. In addition, our methodology is not limited to scRNA-seq, as it could also use spatial transcriptomics data, thus providing insights into cytokine responses within tissue architecture.

By fitting our IL-2 signaling model to *in vitro* dose-response data, we predicted cell type- and variant-specific responses across PBMCs and cell lines. In addition, the model was further validated by correlating model-simulated pSTAT5 with IL-2 autocrine signaling in different CD8^+^ T cell states, and with IL-2-induced transcriptomic responses across immune cell types. These results confirmed our model’s ability not only to predict *in vitro* IL-2 dose-response curves, but also to provide insights into the *in vivo* effects of IL-2^2^, supporting its use beyond *in vitro* conditions.

Although BEMPEG was initially designed to preferentially activate CD8^+^ T cells over Tregs, results from its phase III clinical trials showed that BEMPEG combined with NIVO induced a substantially greater expansion of Tregs than of CD8^+^ T cells, NK cells, and conventional CD4^+^ T cells compared with nivolumab alone^18,30^. These observations align with our model simulations, which predicted preferential STAT5 phosphorylation in Tregs and limited IL-2 signaling in CD8^+^ T and NK cells. Although measurements from the phase III clinical trials^30^ were obtained from peripheral blood rather than the TME, our simulations still offer a potential explanation for the lack of additional clinical benefit from BEMPEG.

Nevertheless, these predictions depend on several assumptions. First, we estimated intratumoral BEMPEG concentrations based on data coming from pre-clinical studies^12,15^, and adjusted them to account for differences in administered doses between the pre-clinical and phase III trials. Second, the RNA-to-protein linear models used to estimate receptor and STAT5 abundances have an intrinsic prediction error, which could affect the downstream model simulations. However, increasing or decreasing BEMPEG concentrations by 10-fold produced similar responses, suggesting our predictions are robust to these kinds of variations. Finally, our simulations did not consider competition between cells for a limited amount of IL-2. Incorporating this mechanism into a spatially resolved model could further shift the balance towards Treg activation, as their higher IL-2RA expression allows them to capture IL-2 more efficiently than other immune cells^23,24^.

This work approaches cytokine engineering from a novel perspective. By treating it as a parameter estimation problem, we defined a cost function based on how well a cytokine variant is directed to a group of target cell types relative to a group of non-target cell types. Applying this methodology, we used our model to infer the optimal binding rates for an IL-2 mutant designed to preferentially activate immune effector cells. While enhancing IL-2RB binding is already an established strategy, our model identified IL-2RG binding as an additional target for improving cell-type selectivity, suggesting that jointly enhancing IL-2RB and IL-2RG binding while retaining WT IL-2RA binding, may further improve immune effector cell selectivity. Supporting this prediction, two structure-guided IL-2 mutants targeting the IL-2RG binding interface (K49R and N119E) showed enhanced targeting of cell lines expressing the dimeric IL-2RB/IL-2RG receptor, which is also expressed by CD8^+^ T and NK cells. These results provide initial experimental support for targeting this interaction to further improve IL-2 cell-type selectivity. However, validation in immune cell types like Tregs, CD8^+^ T, and NK cells still remains as a next step. At the same time, retaining WT IL-2RA binding is consistent with some studies challenging the assumption that a reduced IL-2RA interaction is required for preferential stimulation of CD8^+^ T and NK cells^35^. Finally, the strategy presented here can also complement other IL-2 antitumorigenic engineering approaches, such as CD8 antibody/IL-2 chimeras, conditionally activated IL-2, or cytokine fusions^43–45^.

Finally, to further validate our mechanistic model of IL-2 signaling, we compared its predictive performance with regression-based models trained using the same input parameters and initial conditions (Supplementary Tab. 5). Among the different modeling approaches, only the mechanistic model was able to capture IL-2 responses across all the evaluated experimental conditions, including dose-response curves, autocrine signaling in CD8^+^ T cells, and *in vivo* IL-2-induced transcriptomic responses. These results highlight the importance of incorporating biological mechanisms to predict IL-2 signaling responses.

Although our approach accurately predicted dose-response curves, it showed a reduced performance for certain cell type/variant pairs. However, no systematic bias was detected when errors were grouped by either cell type or variant, suggesting that these errors could arise from experimental differences between data sources or receptor expression variability within a single cell type^2^. Generally, our model required lower dissociation constants than the original experimental values. Farhat et al. reported a similar discrepancy, as their model inferred unusually low receptor abundances when receptor trafficking was omitted^22^. However, omitting receptor trafficking should not explain the differences in our fitted parameters, as our model was trained on dose-response measurements collected approximately 30 minutes after IL-2 stimulation, when receptor degradation is expected to have a limited influence on the measured responses^46^. Furthermore, model simulations reached the steady state before the experimental measurement time (Supplementary Fig. 11). We instead believe differences between experimental and fitted receptor-binding parameters could arise from excluding stabilizing intracellular receptor interactions in binding assays^47^. Such intracellular interactions could explain why differences between fitted and literature *K*_*d*_ values were more pronounced in IL-2RB and IL-2RG than in IL-2RA. IL-2RA has a short, non-functional intracellular domain. Instead, IL-2RB and IL-2RG have intracellular receptor interactions in the JAK region^1^, providing further stabilization of the complex that cannot be measured in binding assays. In addition, while our mechanistic model effectively captures the effect of IL-2 on STAT5 phosphorylation, it omits other transcription factors and pathways, such as STAT1, STAT3, PI3K-AKT, or MAPK, which may have distinct receptor dependencies and downstream transcriptional effects^1,48,49^. Finally, we have to consider that applying our methodology to cytokine-related diseases requires a thorough understanding of their underlying causes.

We believe that mechanistic pathway models, combined with sequencing data, might open the door towards predicting cell population responses by simulating the differential input-output behavior arising from differences in receptor expression among single cells^21^. Our study introduces a straightforward method for simulating tissue-wide cytokine responses without considering cell-cell interactions. Future models could incorporate cytokine crosstalk through systemic, data-based predictive models of transcriptomic responses^2^. This approach would not only analyze the signaling of a specific cytokine, but also shed light on the effect of cytokine-based therapies on the full immune cytokine network. At the same time, given our models’ ability to simulate tissue-wide responses, we demonstrated how this approach can help develop novel cytokine-based therapies with optimized cell specificity. These results place our framework as a new approach that combines mechanistic models with sequencing data and structure-based mutagenesis to perform *in silico* screenings of cytokine therapies.

## Methods

### Gene-specific linear models

To bypass the limitations of quantitative proteomic data availability, we have developed five gene-specific linear models (IL-2RA, IL-2RB, IL-2RG, STAT5A, and STAT5B) that correlate the level of messenger RNA (mRNA) molecules of a gene normalized by TPM (transcripts per million) to the number of proteins per cell corresponding to that gene. We extracted bulk RNA sequencing (bulk RNA-seq) data (normalized by TPM) and protein count data from human PBMCs and human tissues to train and test the linear models^22,50–52^. We trained IL-2RA and IL-2RB using experimental surface measurements in immune cells, and tested them on independent whole-cell protein count measurements in human PBMCs. To remove bias from intracellular receptor pools, we reduced protein counts in the test data by 1/4, following the discovery of intracellular receptor pools for IL-2RB^53^ and the protein count differences between the 2 datasets. Given the low variability of IL-2RG expression among immune cells, its regression model was instead trained using data on human tissues while leaving the PBMCs data as a test. Finally, STAT5 was trained using PBMCs data, with human tissue measurements used as a test. Because proteomic and transcriptomic data are noisy, linear models were trained using the TheilSenRegressor function in the Sklearn package, due to its lower sensitivity to outliers^54^.

### Base IL-2 signaling model

#### Model building

IL-2 signaling models were built using PySB, a Python package for rule-based development of models of biological systems based on ordinary differential equations (ODE)^55^. This methodology allows to bypass the high combinatorial complexity of protein-protein interactions, allowing for quick and easy tuning of ODE models. Our model aimed at simulating IL-2 signaling in a single cell. Therefore, it included three separate compartments (extracellular space, plasma membrane, and cytoplasm). Since the model used compartments, all binding rates were converted from 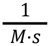 to 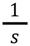 by dividing their value by the Avogadro number (*N*_*a*_ = 6. 023·10^23^) and the volume of the compartment (*V*_*c*_) where the resulting protein complex was not found (Eq. 1)^56^.

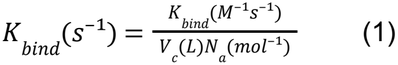

For example, if free IL-2 binds to a surface receptor, the produced IL-2+IL-2RX complex is anchored to the surface, and the binding rate must be divided by the extracellular volume. Instead, if the reaction happens at the plasma membrane, such as in the binding between a complex IL-2+IL-2RX and a second receptor IL-2RY, the binding rate needs to be divided by an effective volume that comes from multiplying the surface area of the cell ( *S* _*cell*_) with the width of the plasma membrane (*W*_*cell*_ = 10^−8^ *m*) (Eq. 2)^56,57^. Similarly, the imputed initial molar concentration of IL-2 was multiplied by the volume of the compartment and the Avogadro number to convert the units to the number of molecules.

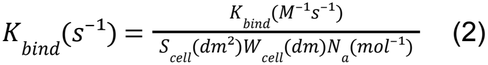

Our IL-2 signaling model had no assumptions on the receptor’s binding order to IL-2. Thus, all possible protein complexes that are combinations of IL-2, IL-2RA, IL-2RB, and IL-2RG were considered, even though the direct binding of IL-2 to IL-2RG is known to be weak (Fig. 1C)^58,59^. This meant that only the reaction rates drove the fluxes between the different possible IL-2+receptor complexes. IL-2 binding to its receptors involves allostery. If a receptor IL-2RX influenced the binding of another receptor IL-2RY to the complex IL-2+IL-2RX, a separate value for the binding/unbinding rates was considered. This was the case, for example, of the binding of IL-2RB to the IL-2+IL-2RA complex ( *Kd*_*IL*−*RA*−*RB*_) ^4,9,60^. Instead, if IL-2RX did not influence the binding to IL-2RY, the model used the binding rate of free IL-2 to IL-2RY, but instead scaled to the surface’s effective volume. This is the case, for example, of the binding of IL-2RA to the IL-2+IL-2RB complex (*Kd*_*IL*−*RA*2_) (Eq. 2)^56,57^.

In the intracellular compartment, JAK transphosphorylation and phosphorylation of key tyrosine residues of IL-2RB were not considered^22,23,25^. Thus, all protein complexes containing at least IL-2, IL-2RB, and IL-2RG could bind free, non-phosphorylated STAT5 through a single domain (*Kd*_*STAT*5_) . Bound STAT5 either detached from IL-2RB or got released immediately after phosphorylation (*K*_*PHOS*_) . Finally, free pSTAT5 was dephosphorylated at a constant rate (*K*_*DEPHOS*_) . Due to the lower parameter importance and fast nature of the intracellular reactions, all STAT5-related reactions were assumed to be in a quasi-steady state (Supplementary Eq. 12-18). Therefore, our model takes extracellular IL-2 concentration, cell-specific receptor and STAT5 levels, and variant-specific binding parameters as inputs and returns the predicted number of pSTAT5 molecules per cell at the steady state (Fig. 1B). We obtained steady-state solutions by numerically integrating the ODE system with SciPy’s odeint function until all model species reached stable values. The final ODE model and its parameter values are provided in Supplementary Eq. 1-11 and Supplementary Tab. 1,2.

### Sensitivity analysis

A major challenge of mechanistic models is the large number of free parameters that can significantly influence the model’s behavior^61,62^. To analyze the sensitivity of the model’s parameters, the Levenberg-Marquardt Hessian matrix (*H*_*ij*_) was computed (Eq. 3)^26^.

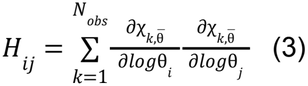

The Hessian matrix allowed us to look at the contribution of parameter combinations, as model parameters can work together or against each other to change the model’s response. For a given parameter vector 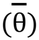, the cost function 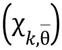 evaluated in the Hessian was a weighted sum of squares of the IL-2 concentration producing 50% of the maximal response (*EC*50) and amplitude (*AMP*) of every variant/cell type pair in the training dataset (Eq. 4).

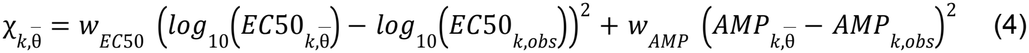

To give the same importance to both metrics and to have a cost function that is bounded between 0 and 1, two weights (*w*_*EC*50_, *w*_*AMP*_) were calculated using the initial parameter dataset from the literature 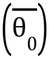 (Eq. 5,6).

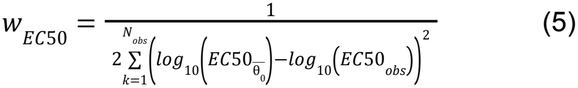

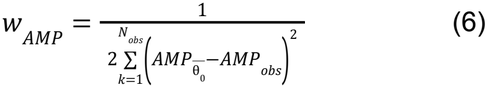

To retrieve the amplitude and EC50 of the dose-response curves, a Hill function was fitted to the experimental assays (*EC*50_*obs*_, *AMP*_*obs*_ ) and the simulated curves 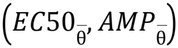 using the Scipy function curve_fit. To compute the Hessian matrix, central differences were used to approximate the partial derivatives in Eq. 3. The contribution of the parameter combinations was obtained by eigendecomposition of the Hessian^26^.

### Parameter inference

Bayesian inference is based on computing a posterior probability distribution (*p*(θ|*x*)) that quantifies the uncertainty of model parameter values after observing training data (*D*), conditioned on a prior probability distribution. The prior (*p*(θ)) represents the prior knowledge of the parameter values before observing the data (Eq. 7)^63^.

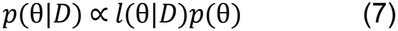

Approximate Bayesian Computation - Sequential Monte Carlo (ABC-SMC) approximates the posterior distribution sequentially in problems with intractable likelihoods. Parameter inference was done using the pyABC implementation of ABC-SMC, using the MulticoreEvalParallel sampler, and an adaptive population strategy with an initial and maximum population of 500 and 1000 individuals. Priors were normally distributed, centered on mean literature-reported values, with a fixed variance (σ^2^ = 0. 3125). Initial parameter values for IL-2 and STAT5 binding events were taken from *in vitro* experiments in the literature, whereas STAT5 phosphorylation and dephosphorylation parameters were retrieved from previously published models (Supplementary Tab. 1,2)^3,4,9,13–15,60,64–73^. Soft bounds penalized individuals with parameters more than 1 order of magnitude from the mean values reported in the literature.

The training data were retrieved from the literature and included dose-response curves from experimental assays across different immune cell types and IL-2 variants with a variety of mutations^3,4,13,14,22^.

### Mutant search algorithm

The mutant search algorithm was also implemented using the pyABC implementation of ABC-SMC, the MulticoreEvalParallel sampler, and an adaptive population strategy with an initial and maximum population of 500 and 1000 individuals. In contrast to parameter inference, priors were uniformly distributed to avoid bias toward WT IL-2 binding values. Soft bounds were implemented in the algorithm to constrain parameter values beyond 1.5 orders of magnitude from the mean WT IL-2 values reported in the literature. The implemented cost function 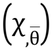 was formulated to approach 0 as the model predicts strong activation of target cells with minimal activation of non-target cells. (Eq. 8-10). Before running the mutant search algorithm, we evaluated which binding rates to mutate by performing a sensitivity analysis using the same cost function (Eq. 8-10).

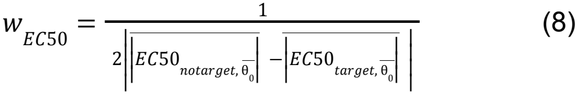

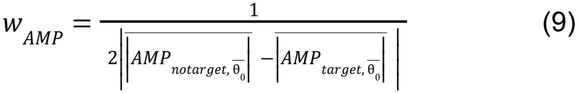

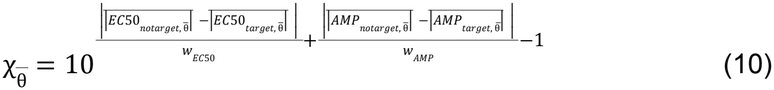

### Simulation of in vitro dose-response curves and CD8^+^ T cell states

We combined all bulk RNA sequencing and absolute proteomics data to simulate *in vitro* dose-response curves^22,50,51,74–76^. For the cell-type-specific initial conditions, measured protein counts were used when available, using linear model-based estimates when experimental measurements were missing. Instead, parameter values were taken from the peak of the ABC-SMC-derived posterior distributions. Finally, cells were stimulated with 20 equally spaced IL-2 concentrations ranging from the maximum to the minimum values used in the corresponding *in vitro* assays.

To simulate the IL-2 response among mouse CD8^+^ T cells, each cell state was simulated using the self-produced IL-2 concentration measured in the culture supernatant^27^. Receptor and STAT5 protein abundances were estimated for each bulk RNA-seq replicate using RNA-to-protein linear models. These estimates were then used to simulate IL-2 signaling at the cell state-specific IL-2 concentration for each of the four biological replicates. Model predictions were compared with the experimental data using the mean pSTAT5 geometric mean fluorescence intensity (gMFI) for each cell state^27^.

### Simulation of in vivo IL-2 response in mice

To predict IL-2 responses in mice, we generated pseudo-bulk data from Cui et al.’s scRNA-seq cytokine perturbation data on mouse lymph nodes^2^ by aggregating counts and normalizing them to CPM for each non-stimulated immune cell type. These data were used to estimate the cell-type-specific protein counts per mean immune cell type using our gene-specific models. Applying the linear models trained on bulk RNA-seq (TPM) to pseudo-bulked single-cell data (CPM) underestimated protein counts. Therefore, the linear models were retrained to account for the different normalization scale (Supplementary Tab. 6). Using the fixed IL-2 concentration reported in Cui et al.’s work (3. 25·10^−6^(*M*)), we used our IL-2 signaling model to estimate the phosphorylated STAT5 in each immune cell type^2^. Then, model-simulated pSTAT5 levels were correlated to Cui et al.’s quantitative representation of the magnitude of the IL-2 transcriptomic response using data from 15 immune cell types^2^.

### Simulation of IL-2 signaling in the TME of metastatic melanoma

To simulate the response in the tumor microenvironment (TME) of metastatic melanoma, we used two scRNA-seq datasets^31,32^. Single cells were reannotated using sc-ImmuCC, and the datasets were harmonized using scGen using its default parameter settings^33,34^. In addition, we further defined cell subtypes by subclustering selected cell populations. PD-1 expression was compared across Leiden clusters of Tregs. Clusters showing significantly increased PD-1 expression (Welch’s t-test, *p* < 0. 01) were annotated as PD-1^+^ Tregs. Similarly, cytotoxic CD8^+^ T cell subtypes were identified in each Leiden cluster by over-representation analysis using a signature composed of granzyme A, B, H, K, and M, perforin, TCF7, TOX, and B3GAT1. Clusters showing significantly increased cytotoxic enrichment (Welch’s t-test, *p* < 0. 01) were annotated as cytotoxic CD8^+^ subtypes (Supplementary Fig. 12).

Single cells from the harmonized dataset of the TME in metastatic melanoma were simulated at a concentration of 1. 63·10^−11^ (*M*) for 1-PEG-IL2 and 4. 74·10 ^−11^ (*M*) for 2-PEG-IL2. This concentration was calculated using the measurements of Charych et al. of BEMPEG variants in B16F10 mouse melanoma tumor tissue and simulated proportions of 1-PEG-IL2 and 2-PEG-IL2^12,15^. Given the lower dose used in phase III clinical trials (from 0.8-2 mg/kg in pre-clinical studies to 0.006 mg/kg in phase 3), we considered a best-case scenario that favors IL-2-induced immune activation with high permeability of BEMPEG variants into the tumor, and the concentrations measured in the pre-clinical stage were divided by 100^12,18^.

After simulating the response, all cells were divided into three groups. On the one hand, because the model indicates that only cells with more than 100 copies of IL-2RB can phosphorylate high levels of STAT5, cells with fewer than 100 IL-2RB receptors were considered non-IL-2 target cells (Supplementary Fig. 13). On the other hand, IL-2 target cells were further divided into activated and inactivated IL-2 target cells, depending on the % of pSTAT5 under treatment conditions, normalized to the maximum % of pSTAT5 in the same single cell at high IL-2 concentrations. To compute the 40% pSTAT5 threshold separating activated and inactivated cells, we took the mean % pSTAT5 in IL-2 target cells with a high absolute number of phosphorylated STAT5.

### Point mutant design using protein structure with FoldX

To find point mutants that stabilize the interaction between IL-2 and IL-2RG, three crystal structures were downloaded from RCSB PDB (IL-2+IL-2RA+IL-2RB+IL-2RG: 2b5i, IL-2+IL-2RB+IL-2RG: 5m5e, 3qaz)^38–40^. First, we removed all mutations from the 3qaz structure using the command “FoldX --command=BuildModel”, leaving a WT IL-2 sequence^37^. Then, all structures were repaired using the “foldx --command=RepairPDB” command. For each .pdb file, we ran “FoldX --command=AnalyseComplex” to retrieve the IL-2 residues interacting with IL-2RG, “FoldX --command=BuildModel” to build every possible mutant per interacting residue, and “FoldX --command=AnalyseComplex” again to retrieve the interaction energy of the newly generated point mutants to IL-2RA, IL-2RB, and IL-2RG separately. Finally, we selected point mutants that strongly decreased the interaction energy between IL-2 and IL-2RG without affecting binding to IL-2RA and IL-2RB. After manually filtering the point mutant list for clashes and other undesirable properties, we were left with 5 point mutants (S130L, S130M, K49R, T123A, N119E) (Supplementary Tab. 4).

### Plasmid generation

All plasmids were generated using Gibson assembly. A gBlock encoding wild-type (WT) human IL-2, preceded by a secretion signal peptide (SSP) and followed by a tobacco etch virus protease cleavage site and an octahistidine tag, was cloned into pcDNA3.1 under the T7 promoter, with an N-terminal HiBiT tag fused to IL-2. Single mutants were generated by PCR using mutation-specific primers. Plasmids were screened by PCR and mutations confirmed by Sanger sequencing (Eurofins Genomics). Primers, plasmids and genetic elements are listed in Supplementary Tab. 7,8.

### Strains, media and growth conditions

The E. coli NEB® 5-alpha High-Efficiency strain (New England Biolabs) was used for cloning and grown at 37°C in Luria-Bertani (LB) medium or on LB agar supplemented with ampicillin (100 µg/mL) (Supplementary Tab. 7). ExpiCHO-S™ cells were cultured in ExpiCHO™ Expression Medium in shake flasks at 37°C, with orbital shaking, ≥ 80% relative humidity and 8% CO_2_, and passaged at 4-6·10^6^ viable cells/mL. HEK-Blue™ cells were cultured in high-glucose DMEM with GlutaMAX™ and sodium pyruvate (Gibco, cat. no. 31966021), supplemented with 10% (v/v) heat-inactivated fetal bovine serum, penicillin–streptomycin (100 U/mL and 100 µg/mL, respectively) and Normocin™ (100 µg/mL). Cells were maintained at 37°C and 5% CO_2_ and passaged at 70% confluence. Both cell lines received puromycin (1 µg/mL), with 1× HEK-Blue™ CLR Selection for HEK-Blue™ IL-2 cells or 1× HEK-Blue™ Selection for HEK-Blue™ CD122/CD132 cells.

### IL-2 expression in CHO cells

ExpiCHO-S™ cells (6.7·10^6^ viable cells/mL, 98% viability) were transfected with plasmids encoding HiBiT-tagged WT IL-2 or its mutants using the ExpiCHO™ Expression System according to the manufacturer’s protocol (Supplementary Tab. 9). Secreted IL-2 was quantified using the Nano-Glo® HiBiT Extracellular Detection System. Protein integrity and consistency of HiBiT-based quantification were assessed by Western blotting using equal amounts of each variant.

Samples (approximately 14 nM) were mixed with 4× Laemmli buffer containing 10% 2-mercaptoethanol (3:1 sample-to-buffer ratio), heated at 95°C for 5 min and cooled on ice for 3 min. Proteins were separated using NuPAGE 4–12% Bis-Tris gels and NZYColour Protein Marker II at 150 V for 1.5 h in 1× NuPAGE™ MOPS SDS Processing Buffer, and transferred to nitrocellulose using iBlot™ 3 Transfer Stacks.

Membranes were blocked for 1 h in TBS containing 3% BSA and 0.05% Tween-20, incubated with anti-HiBiT primary antibody (1:1000, 2 h) and HRP-conjugated anti-mouse IgG secondary antibody (1:5000, 1 h), with three washes after each antibody incubation. All incubations were performed at room temperature using a blocking solution for antibody dilutions. Bands were detected using SuperSignal™ West Pico PLUS Chemiluminescent Substrate and an iBright imaging system, and semi-quantified by densitometry using Fiji.

### HEK-Blue reporter cell assays and data analysis

The biological activity of WT IL-2 and its mutants was assessed by monitoring JAK-STAT activation in HEK-Blue™ IL-2 (InvivoGen, hkb-il2; HEK CD25^+^/CD122^+^/CD132^+^) and HEK-Blue™ CD122/CD132 (InvivoGen, hkb-il2bg; HEK CD25^−^/CD122^+^/CD132^+^) reporter cells according to the manufacturer’s instructions.

IL-2 preparations were adjusted to 10.10 nM in ExpiCHO™ Expression Medium, followed by 11 threefold serial dilutions in DMEM. In flat-bottom 96-well plates, 80 μL of each dilution was mixed with 120 μL of cell suspension (5·10^4^ cells/well), yielding an initial IL-2 concentration of 4.04 nM. Each preparation was tested in duplicate/triplicate in both cell lines and incubated overnight at 37°C and 5% CO_2_.

Supernatants (20 μL) were mixed with 180 μL of resuspended QUANTI-Blue™ Solution in new 96-well plates. After 60 min at 37°C, secreted embryonic alkaline phosphatase (SEAP) activity was quantified by measuring absorbance at 630 nm using a Tecan Infinite® M plex microplate reader. EC50s were estimated using SciPy’s curve_fit function. Bonferroni-adjusted p-values were calculated using SciPy’s implementation of the one-sided Welch’s t-test.

## Data availability

The data and computer code produced in this study are available in the following databases:

- All code used in this work is available via GitHub in: https://github.com/Quim98/IL2_model_publication
- Processed data needed for simulating the model and model predictions are available via Zenodo under the DOI: 10.5281/zenodo.23863356

## Acknowledgements

We thank Marcel Cardona i Collado, Carolina Segura-Morales, Yamile Ana and Atilla Bicer for the support in the experimental validation of the IL-2 mutants. We thank Rahma Hamdani for their support in the structural-based engineering of IL-2 point mutants. We also would like to thank Miquel Anglada-Girotto and Rahma Hamdani for the insightful discussions. We appreciate all the feedback from the members of the LS and JG-O laboratories.

## Author contributions

Conceptualization: QM-B, JG-O, LS; Methodology: QM-B, MA, JG-O, LS; Data Curation: QM-B; Investigation: QM-B; Formal analysis: QM-B, JG-O, LS; Visualization: QM-B; Software: QM-B; Experimental assays: MA; Validation: QM-B, JG-O, LS; Writing - original draft: QM-B; Writing - review & editing: QM-B, MA, JG-O, LS; Supervision: JG-O, LS; Funding acquisition: QM-B, LS; Project administration: QM-B; Resources: LS. All authors read and approved the final manuscript.

