## Supplementary information for "Combining signaling models with sequencing data enables the prediction of variant/cell type-specific IL-2 responses"

##### Table of contents



**Figure 1: Validation of gene-specific linear models**

**Figure 2: ABC-SMC parameter estimation**

**Figure 3: Dose-response curves training dataset**

**Figure 4: IL-2 model performance across datasets, cell types, and IL-2 variants**

**Figure 5: Dose-response curves test dataset**

**Figure 6: Variability in the EC50 among the same conditions**

**Figure 7: Harmonization of scRNA-seq datasets**

**Figure 8: BEMPEG simulations in the TME of metastatic melanoma in higher and lower BEMPEG concentrations**

**Figure 9: Sloppiness analysis and ABC-SMC results for the mutant search**

**Figure 10: Dose-response curves of variants targeting the IL-2RG binding interface**

**Figure 11: Simulated pSTAT5 dynamics in Tregs and $CD8^+$ T cells**

**Figure 12: Subclustering of immune cell populations in the TME of metastatic melanoma**

**Figure 13: pSTAT5 phosphorylation with respect to IL-2RB expression**

**Figure 14: Western blot detection of HiBiT-tagged recombinant human IL-2 and its variants expressed in CHO cells**

**Table 1: Parameter names and meanings**

**Table 2: Literature and estimated parameter values**

**Table 3: Gene-specific linear models**

**Table 4: IL-2 mutants analyzed in this study**

**Table 5: Comparison between models**

**Table 6: Gene-specific linear models (CPM normalization)**

**Table 7: Reagents table**

**Table 8: PCR Primers**

**Table 9: HiBiT quantifications of IL-2 mutants**

**IL-2 signaling model’s ordinary differential equations**

**pSTAT5 quasi-steady state derivation**

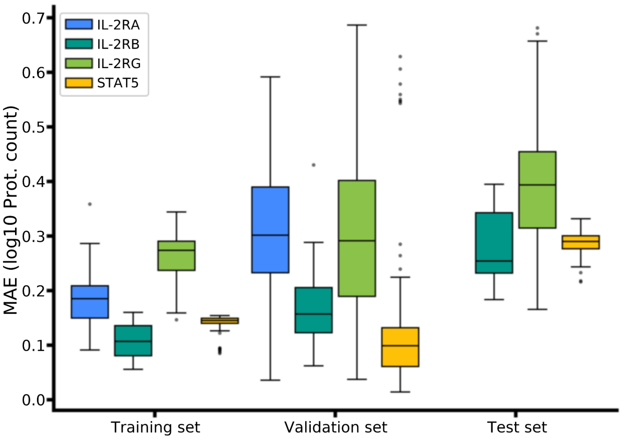


**Figure 1: Validation of gene-specific linear models**

Mean absolute error (MAE) of the RNA-to-protein linear models in the training (N=9-26), validation (N=3), and test (N=5-13) datasets per gene across different training/valdiation splits. We created the training/validation splits by sampling the original training set and removing 3 cell types per gene. We repeated this 100 times, retraining and reevaluating the models at each iteration. Mean Pearson correlation coefficient per sample for experimental and predicted protein counts: Training set=0.98, Validation set=0.98, Test set=0.96. Boxes represent the interquartile range (IQR; Q1-Q3) with the median indicated by a horizontal line, while the whiskers extend to the most extreme points within 1.5×IQR. Protein abundance is measured in protein counts per cell.

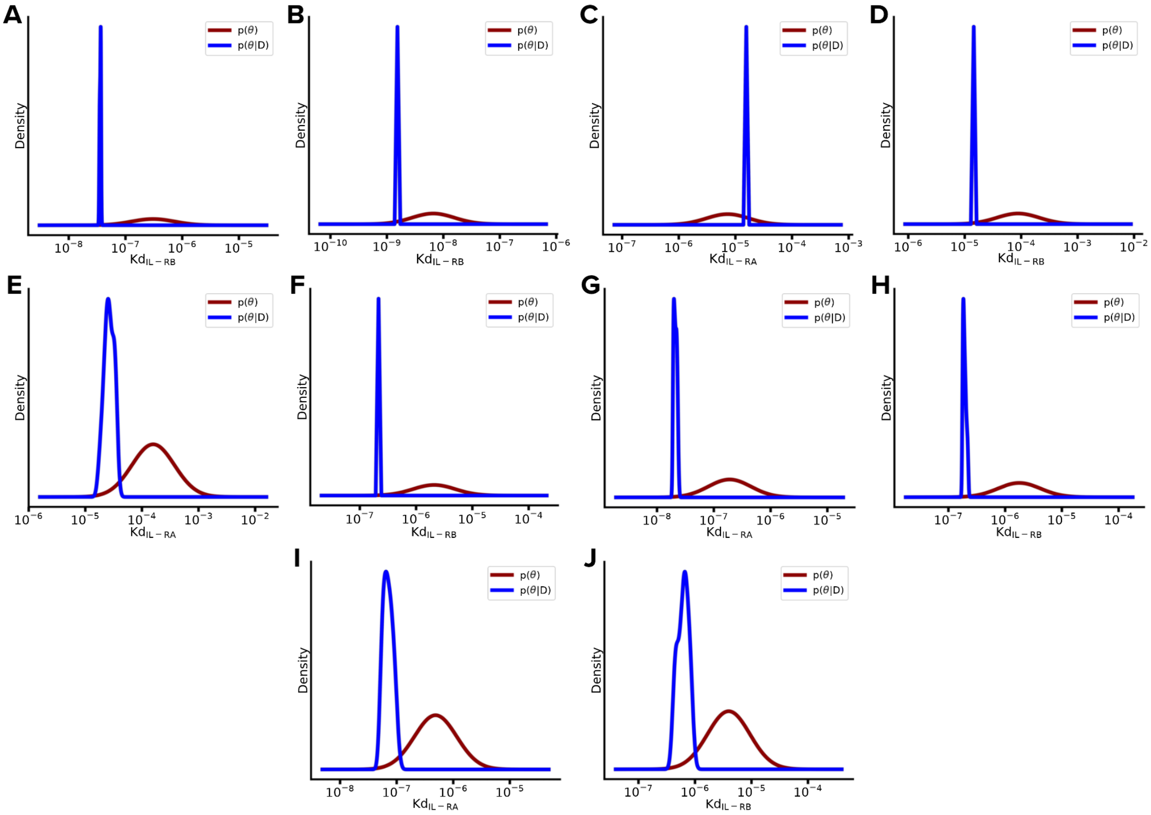


**Figure 2: ABC-SMC parameter estimation**

ABC-SMC-derived prior and posterior distributions of the parameters of non-WT IL-2 variants. ALKS4230: **(A)** $Kd_{IL-RB}$. MDNA11: **(B)** $Kd_{IL-RB}$. NKTR-358: **(C)** $Kd_{IL-RA}$ and **(D)** $Kd_{IL-RB}$. THOR-707: **(E)** $Kd_{IL-RA}$ and **(F)** $Kd_{IL-RB}$. 1-PEG-IL2: **(G)** $Kd_{IL-RA}$ and **(H)** $Kd_{IL-RB}$. 2-PEG-IL2: **(I)** $Kd_{IL-RA}$ and **(J)** $Kd_{IL-RB}$. All parameters are in molar concentration (M).

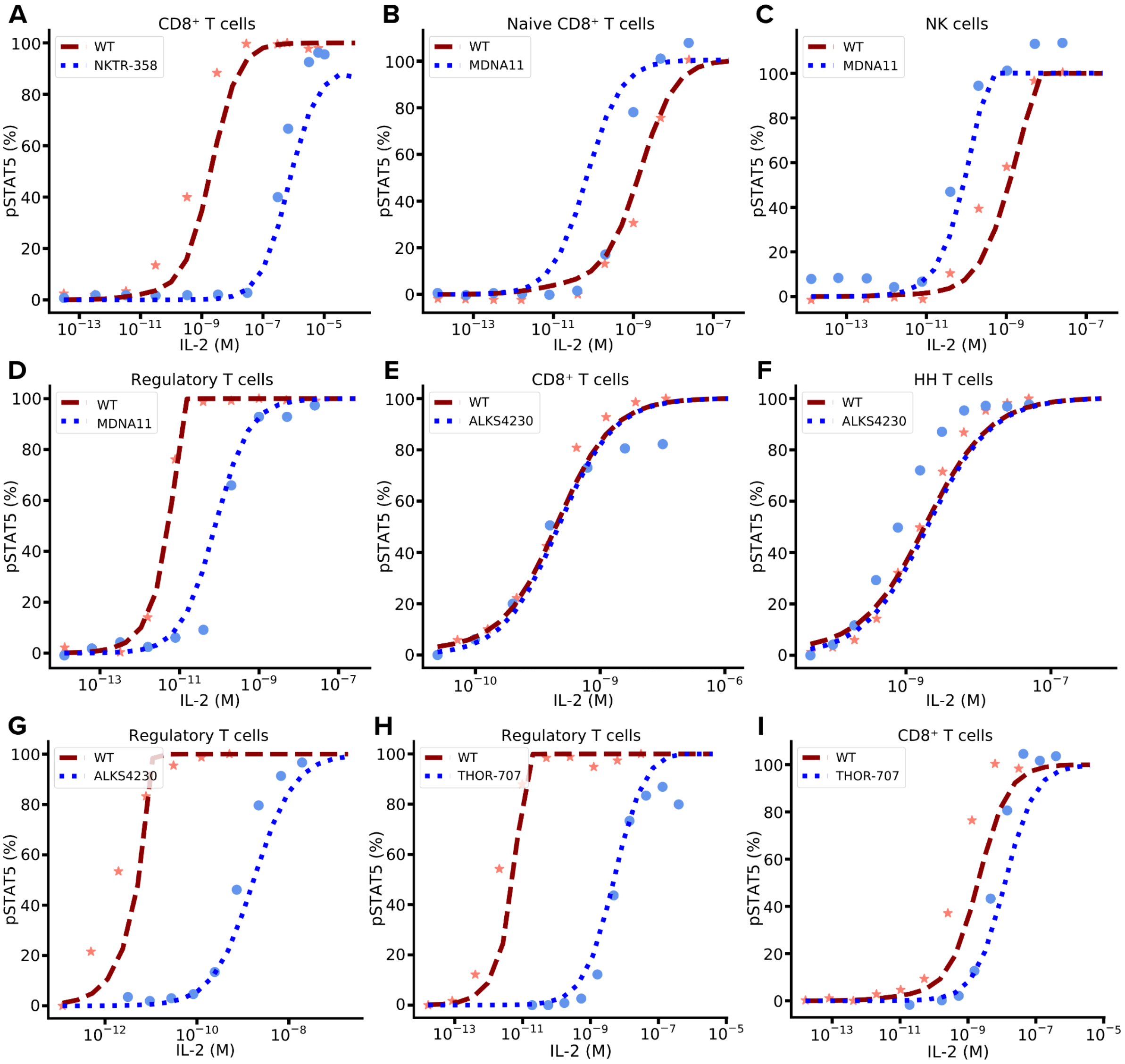


**Figure 3: Dose-response curves training dataset**

Prediction of *in vitro* dose-response curves in different cell types and IL-2 mutants on the training dataset. NKTR-358 mutant in **(A)** $CD8^+$ T cells. MDNA11 mutant in **(B)** naïve $CD8^+$ T cells, **(C)** NK cells, and **(D)** Tregs. ALKS4230 mutant in **(E)** $CD8^+$ T cells, **(F)** ACH-000061 (HH cell line), and **(G)** Tregs. THOR-707 mutant in **(H)** Tregs and **(I)** $CD8^+$ T cells.

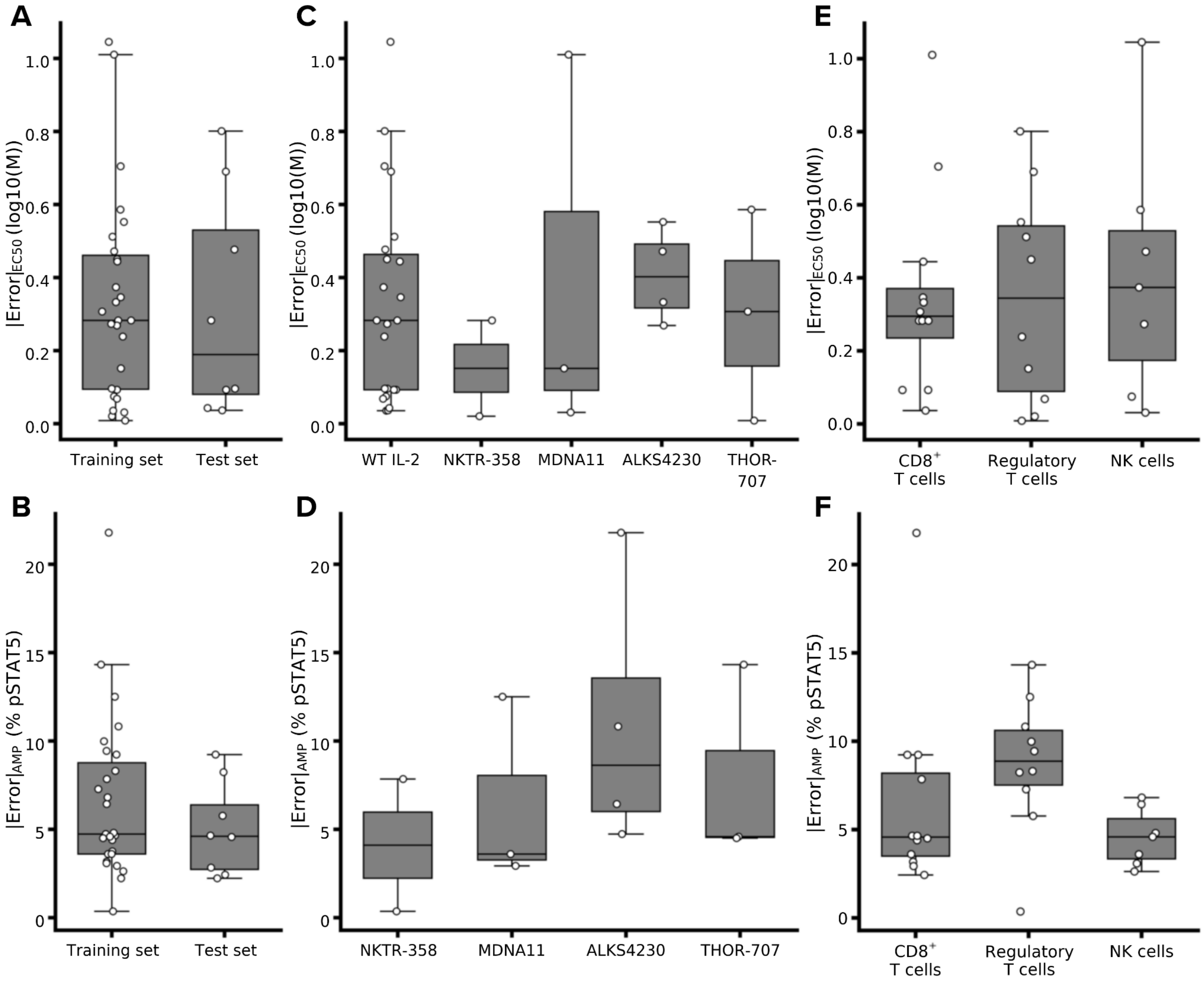



**Figure 4: IL-2 model performance across datasets, cell types, and IL-2 variants**
**(A,B)** Absolute error in the (A) EC50 and (B) amplitude of dose-response curves for the different variants and cell types included in the training (N=27) and test (N=8) datasets $\left(p_{EC50} = 0.56, p_{AMP} = 0.88\right)$. (A,B) P-values were calculated using the SciPy implementation of the t-test with unequal variances. **(C,D)** Absolute error in the (C) EC50 and (D) amplitude of dose-response curves of different IL-2 variants: WT IL-2 (N=23), NKTR-358 (N=2), MDNA11 (N=3), ALKS4230 (N=4), and THOR-707 (N=3) $\left(p_{EC50} = 0.67, p_{AMP} = 0.67\right)$. (D) As the estimated pSTAT5 from IL-2 mutants is normalized to the amplitude of the WT response in the same cell type, WT IL-2 was eliminated. **(E,F)** Absolute error in the (E) EC50 and (F) amplitude of dose-response curves in different cell types: $CD8^+$ T cells (N=12), Regulatory T cells (N=10), and NK cells (N=7) $\left(p_{EC50} = 0.90, p_{AMP} = 0.15\right)$. (C-F) P-values were calculated using the SciPy implementation of the one-way ANOVA test with unequal variances. Amplitudes of the pSTAT5 response $(AMP)$ were normalized to the maximum WT IL-2 response per cell and displayed as a percentage. EC50s are shown in moles per liter $(M)$. Boxes represent the interquartile range (IQR; Q1-Q3) with the median indicated by a horizontal line, while the whiskers extend to the most extreme points within 1.5×IQR.

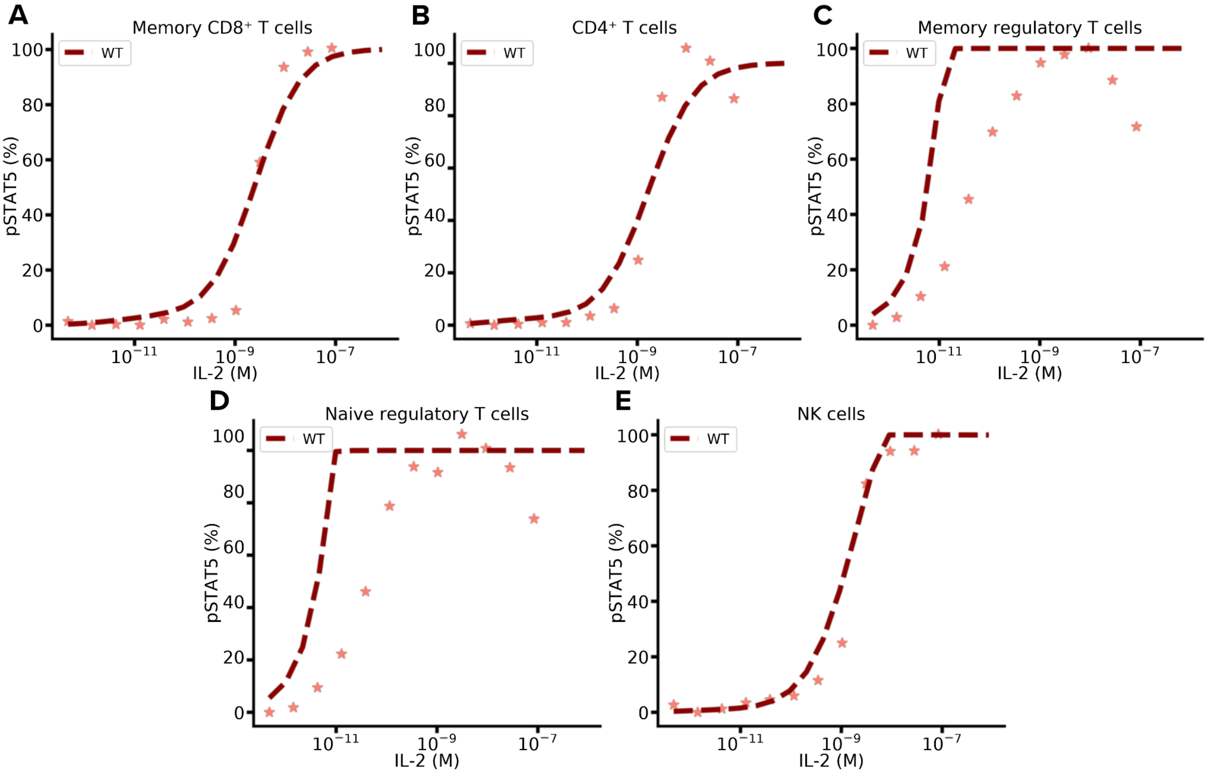


**Figure 5: Dose-response curves test dataset**
(A-C) Prediction of in vitro WT IL-2 dose-response curves in immune cell types on the test dataset. **(A)** Memory $CD4^+$ T cells **(B)** $CD4^+$ T cells **(C)** Memory Tregs **(D)** Naïve Tregs **(E)** NK cells.

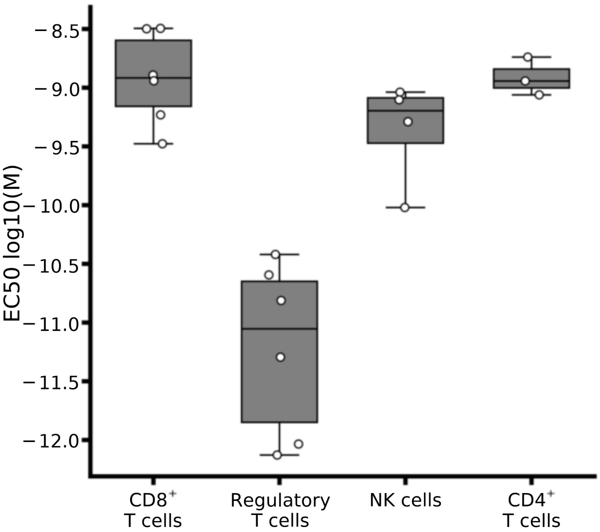


**Figure 6: Variability in the EC50 among the same conditions**
Variability in EC50 values within the same cell type and IL-2 variant due to data being taken from multiple sources. The standard deviation in the EC50s per cell was $\sigma_{CD8} = 0.39$ (N=6), $\sigma_{Tregs} = 0.73$ (N=6), $\sigma_{NK} = 0.45$ (N=4), $\sigma_{CD4} = 0.16$ (N=3), with their mean being $\overline{\sigma} = 0.43$.

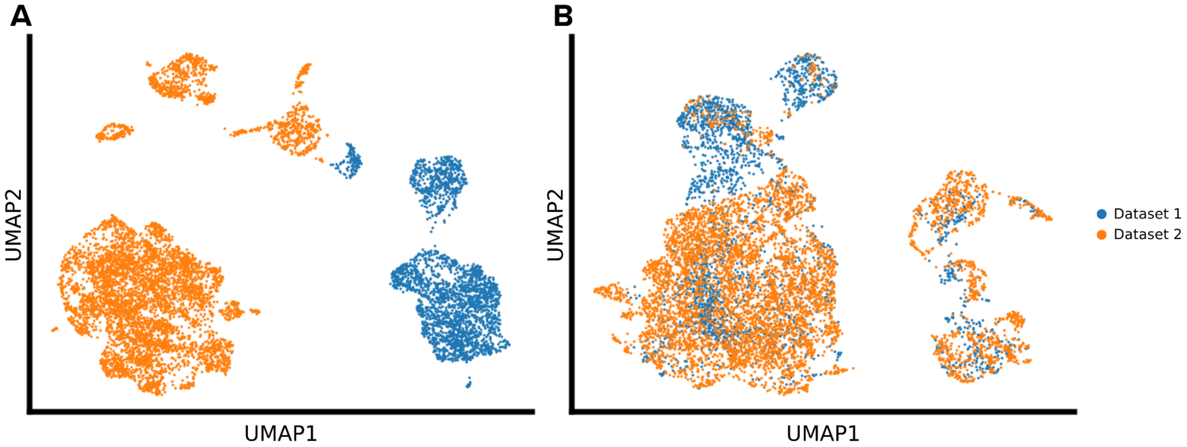


**Figure 7: Harmonization of scRNA-seq datasets**
**(A,B)** UMAP projections of the two scRNA-seq datasets on the TME of metastatic melanoma (A) before and (B) after harmonization with scGen.

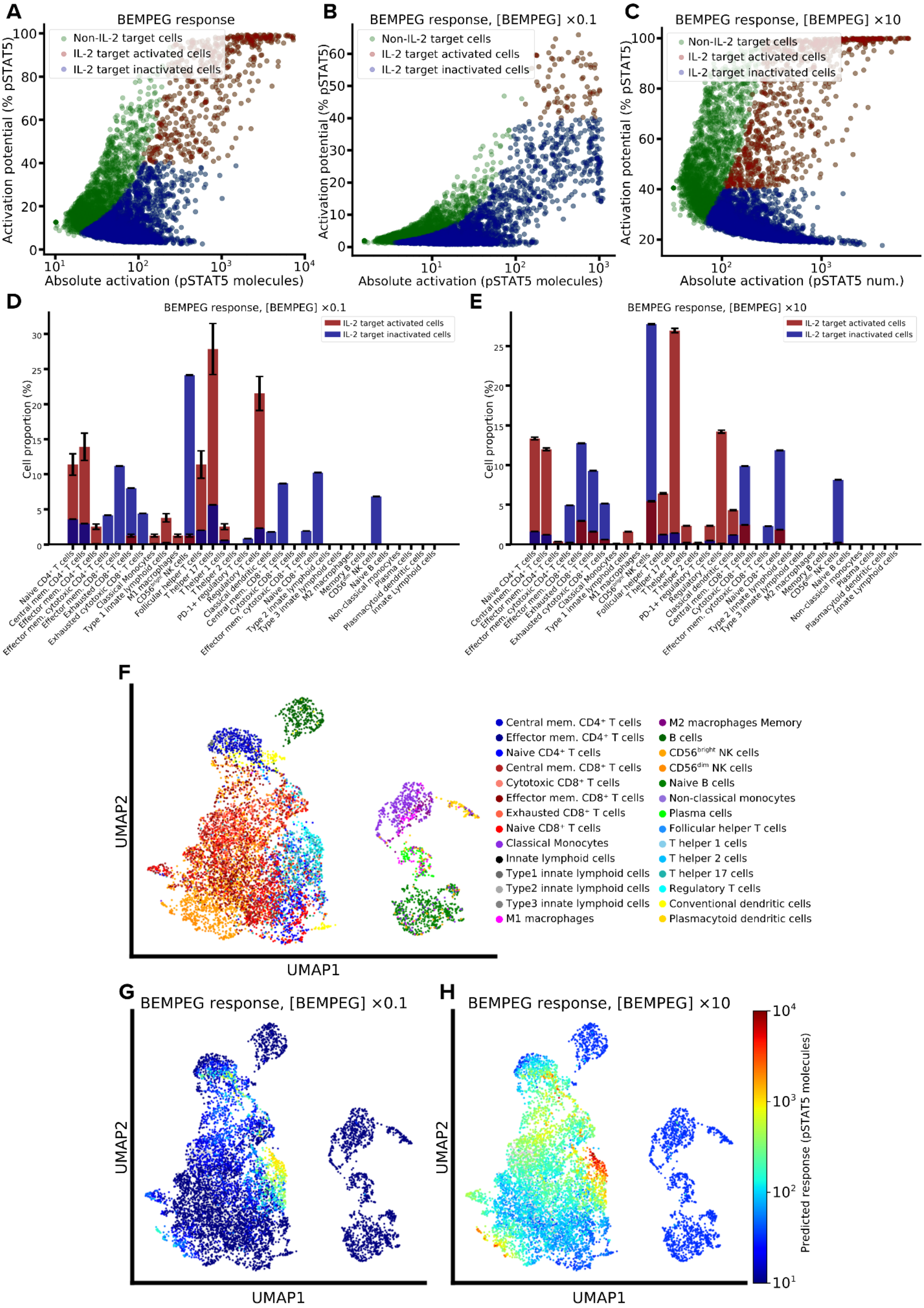

A
BEMPEG response
Non-IL-2 target cells
IL-2 target activated cells
IL-2 target inactivated cells
Activation potential (% pSTAT5)
0
20
40
60
80
100
$10^1$
$10^2$
$10^3$
$10^4$
Absolute activation (pSTAT5 molecules)
B
BEMPEG response, [BEMPEG] ×0.1
Non-IL-2 target cells
IL-2 target activated cells
IL-2 target inactivated cells
Activation potential (% pSTAT5)
0
10
20
30
40
50
60
$10^1$
$10^2$
$10^3$
Absolute activation (pSTAT5 molecules)
C
BEMPEG response, [BEMPEG] ×10
Non-IL-2 target cells
IL-2 target activated cells
IL-2 target inactivated cells
Activation potential (% pSTAT5)
20
40
60
80
100
$10^2$
$10^3$
Absolute activation (pSTAT5 num.)
D
BEMPEG response, [BEMPEG] ×0.1
IL-2 target activated cells
IL-2 target inactivated cells
Cell proportion (%)
0
5
10
15
20
25
30
Naive $CD4^+$ T cells
Central mem. $CD4^+$ T cells
Effector mem. $CD4^+$ T cells
Effector mem. cytotoxic $CD4^+$ T cells
Effector mem. $CD8^+$ T cells
Exhausted $CD8^+$ T cells
Exhausted cytotoxic $CD8^+$ T cells
Classical Monocytes
Type 1 innate lymphoid cells
M1 macrophages
$CD56^{bright}$ NK cells
Follicular helper T cells
T helper 17 cells
T helper 1 cells
T helper 2 cells
PD-1+ regulatory T cells
Regulatory T cells
Classical dendritic cells
Central mem. $CD8^+$ T cells
Cytotoxic $CD8^+$ T cells
Effector mem. cytotoxic $CD8^+$ T cells
Naive $CD8^+$ T cells
Type 2 innate lymphoid cells
Type 3 innate lymphoid cells
M2 macrophages
Memory B cells
$CD56^{dim}$ NK cells
Naive B cells
Non-classical monocytes
Plasma cells
Plasmacytoid dendritic cells
Innate Lymphoid cells
E
BEMPEG response, [BEMPEG] ×10
IL-2 target activated cells
IL-2 target inactivated cells
Cell proportion (%)
0
5
10
15
20
25
Naive $CD4^+$ T cells
Central mem. $CD4^+$ T cells
Effector mem. $CD4^+$ T cells
Effector mem. cytotoxic $CD4^+$ T cells
Effector mem. $CD8^+$ T cells
Exhausted $CD8^+$ T cells
Exhausted cytotoxic $CD8^+$ T cells
Classical Monocytes
Type 1 innate lymphoid cells
M1 macrophages
$CD56^{bright}$ NK cells
Follicular helper T cells
T helper 17 cells
T helper 1 cells
T helper 2 cells
PD-1+ regulatory T cells
Regulatory T cells
Classical dendritic cells
Central mem. $CD8^+$ T cells
Cytotoxic $CD8^+$ T cells
Effector mem. cytotoxic $CD8^+$ T cells
Naive $CD8^+$ T cells
Type 2 innate lymphoid cells
Type 3 innate lymphoid cells
M2 macrophages
Memory B cells
$CD56^{dim}$ NK cells
Naive B cells
Non-classical monocytes
Plasma cells
Plasmacytoid dendritic cells
Innate Lymphoid cells
F
UMAP2
UMAP1
Central mem. $CD4^+$ T cells
Effector mem. $CD4^+$ T cells
Naive $CD4^+$ T cells
Central mem. $CD8^+$ T cells
Cytotoxic $CD8^+$ T cells
Effector mem. $CD8^+$ T cells
Exhausted $CD8^+$ T cells
Naive $CD8^+$ T cells
Classical Monocytes
Innate lymphoid cells
Type1 innate lymphoid cells
Type2 innate lymphoid cells
Type3 innate lymphoid cells
M1 macrophages
M2 macrophages Memory
B cells
$CD56^{bright}$ NK cells
$CD56^{dim}$ NK cells
Naive B cells
Non-classical monocytes
Plasma cells
Follicular helper T cells
T helper 1 cells
T helper 2 cells
T helper 17 cells
Regulatory T cells
Conventional dendritic cells
Plasmacytoid dendritic cells
G
BEMPEG response, [BEMPEG] ×0.1
UMAP2
UMAP1
H
BEMPEG response, [BEMPEG] ×10
UMAP2
UMAP1
$10^4$
$10^3$
$10^2$
$10^1$
Predicted response (pSTAT5 molecules)

#### Figure 8: BEMPEG simulations in the TME of metastatic melanoma in higher and lower BEMPEG concentrations

Model simulation of the effect of IL-2-based therapies in metastatic melanoma using our harmonized scRNA-seq dataset of the TME. **(A-E)** Distribution and proportion of cells in the IL-2 target cell types that are predicted to be activated or remain inactivated by BEMPEG therapy at (A) the original concentration, (B,D) 10 times lower concentration, and (C,E) 10 times higher concentration. **(F-H)** UMAP projection of our harmonized scRNA-seq dataset on the TME of metastatic melanoma from 38 patients, showing (F) the different immune cell types and model-predicted IL-2 pathway activation (pSTAT5 molecules per cell) for BEMPEG therapy at (G) 10 times lower concentration and (H) 10 times higher concentration.

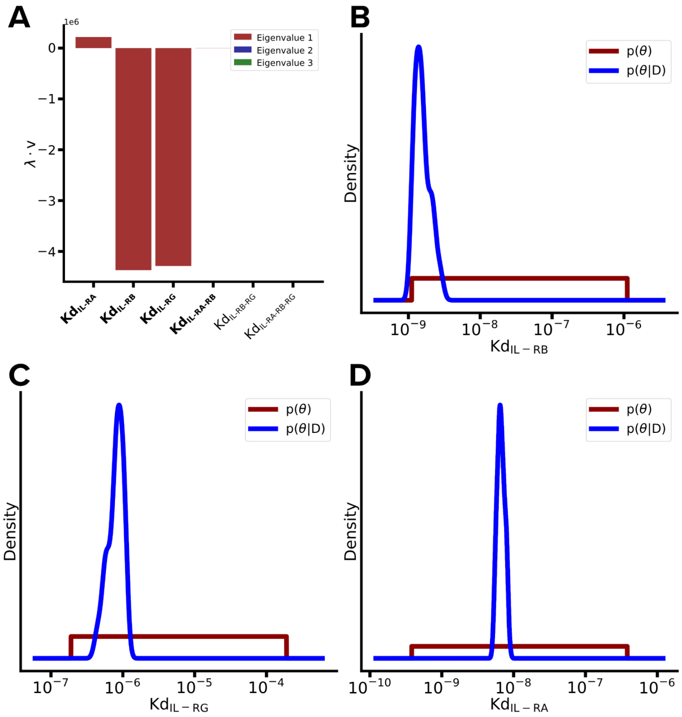


#### Figure 9: Sloppiness analysis and ABC-SMC results for the mutant search

**(A)** Weighted directions of the top 3 eigenvectors with higher eigenvalues of the Hessian matrix of the novel mutant’s sloppiness analysis. **(B,D)** ABC-SMC-derived prior and posterior distributions of the parameters for the proposed variant that targets immune-stimulating cells: (B) $Kd_{IL-RB}$, (C) $Kd_{IL-RG}$ and (D) $Kd_{IL-RA}$.

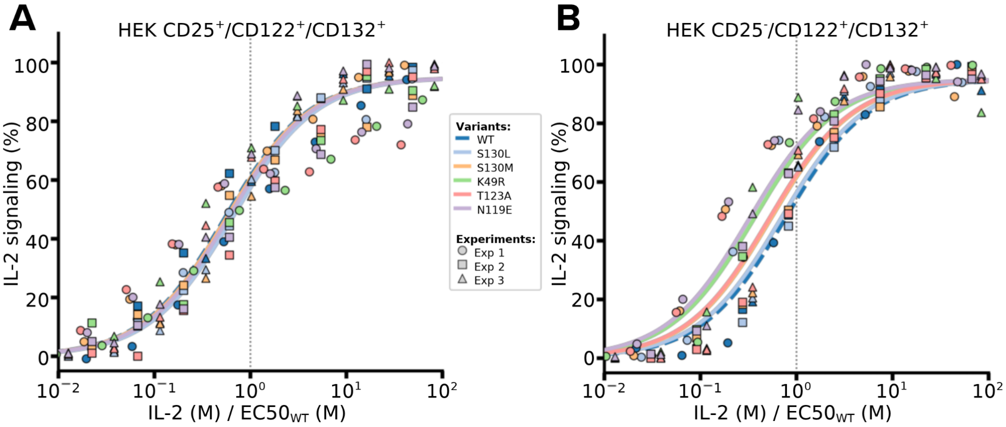


**Figure 10: Dose-response curves of variants targeting the IL-2RG binding interface**

**(A,B)** *In vitro* dose-response curves for each IL-2 mutant targeting the IL-2RG binding interface in Hek-Blue$^{TM}$ reporter cells expressing the (A) trimeric high-affinity receptor (HEK CD25$^+$/CD122$^+$/CD132$^+$) or the (B) dimeric low-affinity receptor (HEK CD25$^-$/CD122$^+$/CD132$^+$). IL-2 concentrations were normalized to the mean WT EC50 per experiment to compensate for differences across the 3 experiments. For each experiment, the mean IL-2 signaling response per mutant is shown. WT IL-2 EC50s and Hill curves shown in the figure were calculated using Scipy function curve_fit.

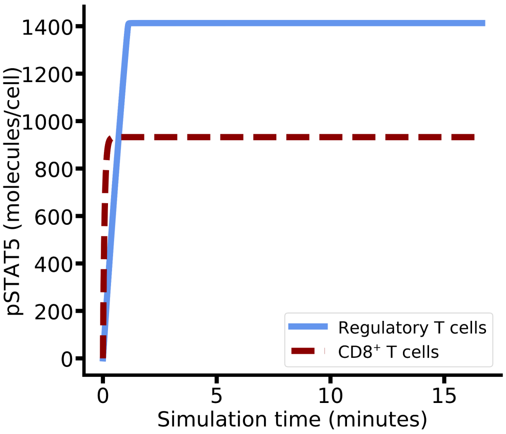


**Figure 11: Simulated pSTAT5 dynamics in Tregs and CD8$^+$ T cells**

Time courses of phosphorylated STAT5 (molecules/cell) predicted by the model after stimulation with WT IL-2 at saturating conditions (Tregs: $10^{-10}(M)$, CD8$^+$ T cells: $10^{-8}(M)$).

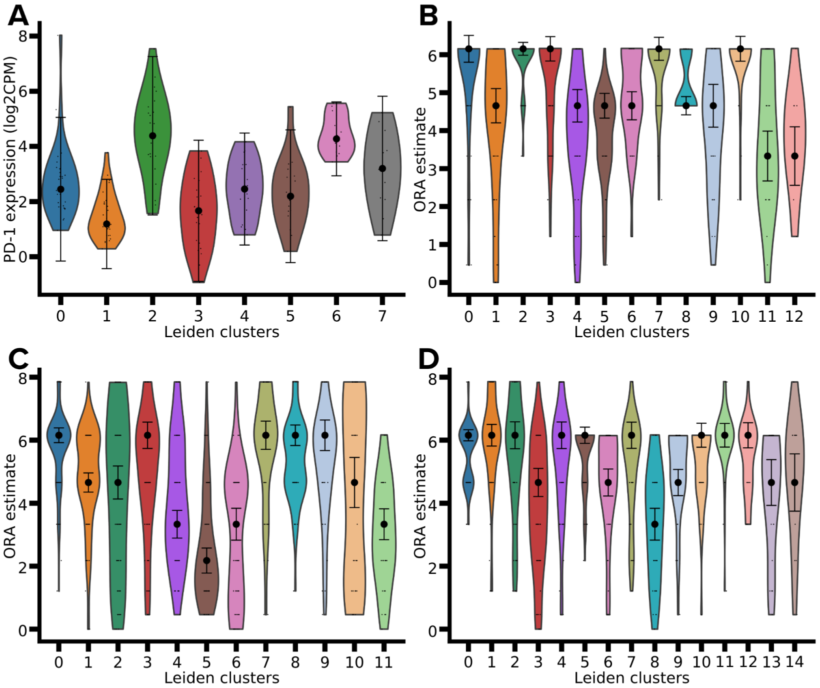


**Figure 12: Subclustering of immune cell populations in the TME of metastatic melanoma**

**(A)** PD-1 expression across Leiden clusters generated from Tregs. Clusters with significantly increased PD-1 expression were annotated as $PD\text{-}1^+$ Tregs. **(B-D)** Cytotoxic enrichment score across Leiden clusters generated from (B) $CD8^+$ effector memory, (C) $CD8^+$ central memory, and (D) $CD8^+$ exhausted cells, respectively. Clusters with significantly increased cytotoxic enrichment score were annotated as cytotoxic $CD8^+$ subtypes. Violin plots show the distribution of PD-1 expression or Cytotoxic enrichment score across cells within each Leiden cluster. Black dots indicate medians and error bars indicate 95% confidence intervals. Significance was assessed using the SciPy implementation of the t-test with unequal variances $(p < 0.01)$.

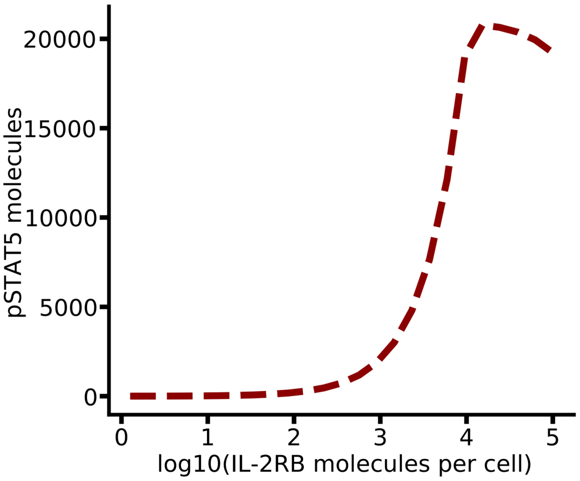


**Figure 13: pSTAT5 phosphorylation with respect to IL-2RB expression**

The model predicts that cells with less than 100 copies of IL-2RB don’t phosphorylate STAT5 significantly at high IL-2 concentrations.

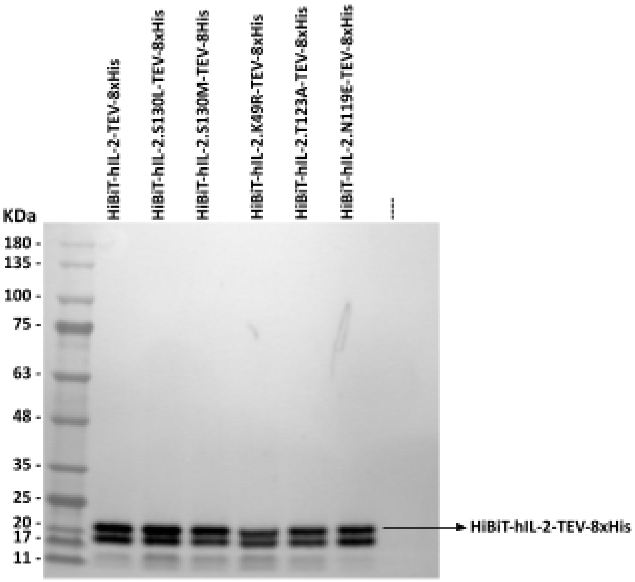


**Figure 14: Western blot detection of HiBiT-tagged recombinant human IL-2 and its variants expressed in CHO cells**

Western blot analysis of culture supernatants from ExpiCHO-S™ cells transfected with plasmids encoding wild-type (WT) human IL-2 or single-point mutants. Equivalent amounts of IL-2 variants, as determined by HiBiT-based quantification, were loaded to assess protein integrity and compare relative band intensities. Proteins were detected using an anti-HiBiT monoclonal antibody (Promega, N7200), followed by an HRP-conjugated anti-mouse IgG secondary antibody (Sigma-Aldrich, A6782). Bands corresponding to HiBiT-hIL-2-TEV-8His proteins were detected at approximately 21.8 kDa, as indicated.

| Parameter | Meaning | Units |
| --- | --- | --- |
| Vol_EC | Extracellular volume | $m^3$ |
| S_cell | Cell’s surface area | $m^2$ |
| W_cell | Cell’s surface width | m |
| Vol_cell | Cell’s volume | $m^3$ |
| Kd_IL-RA | Dissociation constant of the binding of free IL-2 to IL-2RA | M |
| K_IL_RA_f | Binding rate of free IL-2 to IL-2RA | 1/M·s |
| K_IL_RA_b | Unbinding rate of free IL-2 to IL-2RA | 1/s |
| Kd_IL-RB | Dissociation constant of the binding of free IL-2 to IL-2RB | M |
| K_IL_RB_f | Binding rate of free IL-2 to IL-2RB | 1/M·s |
| K_IL_RB_b | Unbinding rate of free IL-2 to IL-2RB | 1/s |
| Kd_IL-RG | Dissociation constant of the binding of free IL-2 to IL-2RG | M |
| K_IL_RG_f | Binding rate of free IL-2 to IL-2RG | 1/M·s |
| K_IL_RG_b | Unbinding rate of free IL-2 to IL-2RG | 1/s |
| Kd_IL-RA-RB | Dissociation constant of the binding of the complex IL-2+IL-2RA to IL-2RB | M |
| K_IL_RA_RB_f | Binding rate of free IL-2+IL-2RA to IL-2RB | 1/M·s |
| K_IL_RA_RB_b | Unbinding rate of free IL-2+IL-2RA to IL-2RB | 1/s |
| Kd_IL-RB-RG | Dissociation constant of the binding of the complex IL-2+IL-2RB to IL-2RG | M |
| K_IL_RB_RG_f | Binding rate of free IL-2+IL-2RB to IL-2RG | 1/M·s |
| K_IL_RB_RG_b | Unbinding rate of free IL-2+IL-2RB to IL-2RG | 1/s |
| Kd_IL-RA-RB-RG | Dissociation constant of the binding of the complex IL-2+IL-2RA+IL-2RB to IL-2RG | M |
| K_IL_RA_RB_RG_f | Binding rate of free IL-2+IL-2RA+IL-2RB to IL-2RG | 1/M·s |
| K_IL_RA_RB_RG_b | Unbinding rate of free IL-2+IL-2RA+IL-2RB to IL-2RG | 1/s |
| KdSTAT5 | Dissociation constant of the binding of signaling capable IL-2 complexes to STAT5 | M |
| K_STAT5_f | Binding rate of signaling capable IL-2 complexes to STAT5 | 1/M·s |
| K_STAT5_b | Unbinding rate of signaling capable IL-2 complexes to STAT5 | 1/s |
| K_PHOS | Phosphorylation rate of STAT5 | 1/s |
| K_DEPHOS | Dephosphorylation rate of STAT5 | 1/s |

#### Table 1: Parameter names and meanings

Parameter names of the IL-2 signaling model and their respective meanings. Even though the model’s input consists of binding or forward rates $\left(K_f\right)$ and unbinding or backward rates $\left(K_b\right)$, dissociation constants $\left(K_d = K_b/K_f\right)$ were used for the model’s analysis for a simpler understanding of the model’s behavior, as all model outputs were taken from the steady state.

| Variant | Parameter | Literature range value | Literature value | Estimated value | References |
| --- | --- | --- | --- | --- | --- |
| WT | Vol_EC | - | 1.00e-10 | - | 71 |
| WT | S_cell | 1.30e-8-1.40e-8 | 1.4e-8 | - | 72,73 |
| WT | W_cell | - | 1.00e-7 | - | 74 |
| WT | Vol_cell | 2.60e-12-5.00e-12 | 3.00e-12 | - | 75,76 |
| WT | Kd_IL-RA | 4.30e-9-1.00e-8 | 1.06e-8 | - | 4,9,13,65 |
| WT | K_IL_RA_f | 7.80e6-4.50e7 | 1.87e7 | - | 9,65 |
| WT | K_IL_RA_b | 2.50e-1-4.10e-1 | 2.00e-1 | 2.20e-1 | 9,65 |
| WT | Kd_IL-RB | 1.44e-7-5.30e-7 | 3.06e-7 | - | 4,9,13,65 |
| WT | K_IL_RB_f | 1.27e6-1.30e6 | 1.28e6 | - | 9,65 |
| WT | K_IL_RB_b | 1.98e-1-6.60e-1 | 3.90e-1 | 4.51e-2 | 9,65 |
| WT | Kd_IL-RG | - | 5.00e-5 | - | 65 |
| WT | K_IL_RG_f | - | 4.91e6 | - | ** |
| WT | K_IL_RG_b | - | 2.45e2 | 2.94e1 | * |
| WT | Kd_IL-RA-RB | 7.10e-11-6.30e-8 | 1.52e-9 | - | 4,9,65 |
| WT | K_IL_RA_RB_f | - | 2.32e7 | - | 9 |
| WT | K_IL_RA_RB_b | - | 3.53e-2 | 4.05e-3 | 9 |
| WT | Kd_IL-RB-RG | - | 1.50e-9 | - | 65 |
| WT | K_IL_RB_RG_f | - | 2.32e7 | - | ** |
| WT | K_IL_RB_RG_b | - | 3.48e-2 | - | * |
| WT | Kd_IL-RA-RB-RG | - | 1.50e-9 | - | 65 |
| WT | K_IL_RA_RB_RG_f | - | 2.32e7 | - | *** |
| WT | K_IL_RA_RB_RG_b | - | 2.78e-1 | - | * |
| WT | KdSTAT5 | - | 3.75e-5 | - | 77 |
| WT | K_STAT5_f | - | 7.14e6 | - | 78 |
| WT | K_STAT5_b | - | 2.68e2 | - | 78 |
| WT | K_PHOS | 1.00e-3-1.00e-2 | 3.16e-3 | - | 78 |
| WT | K_DEPHOS | 4.70e-5-2.00e-8 | 6.70e-4 | - | 78,79,80 |
| NKTR-358 | Kd_IL-RA | - | 7.30e-6 | - | 4 |
| NKTR-358 | K_IL_RA_f | 7.80e6-4.50e7 | 1.87e7 | - | 9,65 |
| NKTR-358 | K_IL_RA_b | - | 1.37e2 | 2.98e2 | * |
| NKTR-358 | Kd_IL-RB | - | 8.80e-5 | - | 4 |
| NKTR-358 | K_IL_RB_f | 1.27e6-1.30e6 | 1.28e6 | - | 9,65 |
| NKTR-358 | K_IL_RB_b | - | 1.13e2 | 1.80e1 | * |
| NKTR-358 | Kd_IL-RA-RB | - | 1.70e-6 | - | 4 |
| NKTR-358 | K_IL_RA_RB_f | - | 2.32e7 | - | 9 |
| NKTR-358 | K_IL_RA_RB_b | - | 3.94e1 | - | * |
| MDNA11 | K_IL_RA_f | - | 0 | - | 14 |
| MDNA11 | K_IL_RA_b | - | 0 | - | 14 |
| MDNA11 | Kd_IL-RB | - | 6.60e-9 | - | 14 |
| MDNA11 | K_IL_RB_f | 1.27e6-1.30e6 | 1.28e6 | - | 9,65 |
| MDNA11 | K_IL_RB_b | - | 8.48e-3 | 2.01e-3 | * |
| ALKS 4230 | K_IL_RA_f | - | 0 | - | 3 |
| ALKS 4230 | K_IL_RA_b | - | 0 | - | 3 |
| ALKS 4230 | K_IL_RB_f | 1.27e6-1.30e6 | 1.28e6 | - | 9,65 |
| ALKS 4230 | K_IL_RB_b | 1.98e-1-6.60e-1 | 3.90e-1 | 4.70e-2 | 9,65 |
| THOR-707 | Kd_IL-RA | - | 1.58e-4 | - | 13 |
| THOR-707 | K_IL_RA_f | - | 1.14e2 | - | 13 |
| THOR-707 | K_IL_RA_b | - | 1.80e-2 | 2.88e-3 | 13 |
| THOR-707 | Kd_IL-RB | - | 2.09e-6 | - | 13 |
| THOR-707 | K_IL_RB_f | - | 1.80e5 | - | 13 |
| THOR-707 | K_IL_RB_b | - | 3.70e-1 | 3.77e-2 | 13 |
| THOR-707 | K_IL_RA_RB_f | - | 2.32e7 | - | 9 |
| THOR-707 | K_IL_RA_RB_b | - | 2.41e-1 | - | **** |
| 1-PEG-IL2 | Kd_IL-RA | - | 1.89e-7 | - | 15 |
| 1-PEG-IL2 | K_IL_RA_f | - | 8.33e5 | - | 15 |
| 1-PEG-IL2 | K_IL_RA_b | - | 1.58e-1 | 1.65e-2 | 15 |
| 1-PEG-IL2 | Kd_IL-RB | - | 3.11e-7 | - | 15 |
| 1-PEG-IL2 | K_IL_RB_f | - | 3.56e5 | - | 15 |
| 1-PEG-IL2 | K_IL_RB_b | - | 1.11e-1 | 5.18e-2 | 15 |
| 1-PEG-IL2 | Kd_IL-RA-RB | - | 1.77e-6 | - | 15 |
| 1-PEG-IL2 | K_IL_RA_RB_f | - | 2.82e5 | - | 15 |
| 1-PEG-IL2 | K_IL_RA_RB_b | - | 4.99e-1 | 1.15e-2 | 15 |
| 2-PEG-IL2 | Kd_IL-RA | - | 4.86e-7 | - | 15 |
| 2-PEG-IL2 | K_IL_RA_f | - | 3.74e5 | - | 15 |
| 2-PEG-IL2 | K_IL_RA_b | - | 1.82e-1 | 2.42e-2 | 15 |
| 2-PEG-IL2 | Kd_IL-RB | - | 4.48e-7 | - | 15 |
| 2-PEG-IL2 | K_IL_RB_f | - | 2.41e5 | - | 15 |
| 2-PEG-IL2 | K_IL_RB_b | - | 1.08e-1 | 1.10e-1 | 15 |
| 2-PEG-IL2 | Kd_IL-RA-RB | - | 3.95e-6 | - | 15 |
| 2-PEG-IL2 | K_IL_RA_RB_f | - | 1.66e5 | - | 15 |
| 2-PEG-IL2 | K_IL_RA_RB_b | - | 6.56e-1 | 1.18e-2 | 15 |

#### Table 2: Literature and estimated parameter values

Parameter values of the IL-2 signaling model extracted from the literature and estimated through ABC-SMC: Parameter values corresponding to the literature are the mean of the literature values. Estimated values correspond to the values that maximize their posterior distributions. *Unbinding rate calculated by multiplying the binding rate by its dissociation rate. **Binding rate extracted from binding of free IL-2 to IL-2RA and IL-2RB. ***Binding rate extracted from binding of the complex IL-2+IL-2RA and IL-2RB. **** Calculated from the ratio between WT and mutant binding of free IL-2 to IL-2RB.

| Gene | Intercept | Slope |
| --- | --- | --- |
| IL2RA_HUMAN | 0.84 | 0.26 |
| IL2RB_HUMAN | -0.31 | 0.36 |
| IL2RG_HUMAN | 2.40 | 0.12 |
| STA5A_HUMAN | 4.21 | 0.19 |
| STA5B_HUMAN | 3.96 | 0.13 |

#### Table 3: Gene-specific linear models

Intercept and slope for each gene-specific linear model used to estimate protein copy numbers from RNA sequencing data.

| Mutant | IL-2RA binding (ΔΔG, kcal/mol) | IL-2RB binding (ΔΔG, kcal/mol) | | | IL-2RG binding (ΔΔG, kcal/mol) | | |
| --- | --- | --- | --- | --- | --- | --- | --- |
| | **2B5I** | **2B5I** | **5M5E** | **3QAZ** | **2B5I** | **5M5E** | **3QAZ** |
| S130L | 0.00 | 0.00 | 0.00 | 0.00 | -2.23 | -3.18 | -1.33 |
| S130M | 0.00 | 0.00 | 0.00 | 0.00 | -2.05 | -3.62 | -2.84 |
| K49R | 0.00 | 0.00 | 0.00 | 0.00 | -0.10 | -0.09 | 0.02 |
| T123A | 0.00 | 0.00 | 0.00 | 0.00 | 1.01 | 0.94 | 0.68 |
| N119E | 0.00 | 0.00 | 0.00 | 0.00 | 0.47 | -0.85 | -0.76 |

#### Table 4: IL-2 mutants analyzed in this study

Changes in the interaction energy of each of the IL-2 point mutants analyzed in this study for IL-2RA, IL-2RB and IL-2RG (ΔΔG, kcal/mol) with respect to WT IL-2. Calculations were done using FoldX5.1 in three IL-2 crystal structures deposited in the PDB (PDB: 2B5I, resolution 2.30 Å; 5M5E, resolution 2.30 Å; 3QAZ, resolution 3.80 Å).

| Model | EC50 train | AMP train | EC50 test | AMP test | SCC ($CD8^+$ T cell state) | SCC (RNA response) |
|---|---|---|---|---|---|---|
| Linear | 1.24 | 20.08 | 0.92 | 16.21 | 0.39 | -0.63 |
| Poly | 1.11 | 15.71 | 0.96 | 15.69 | 0.39 | 0.51 |
| Spline | 1.32 | 16.44 | 0.86 | 18.38 | 0.40 | 0 |
| Mech | 0.34 | 6.46 | 0.32 | 4.93 | 0.96 | 0.71 |

**Table 5: Comparison between models**
Comparison between our mechanistic IL-2 signaling model and other model topologies (linear models, 2nd degree polynomial models and spline models, respectively). Dose-response train and test datasets were evaluated using mean absolute error (MAE) in the concentration at which 50% of the maximum response is achieved (EC50) and the amplitude (AMP) of the response. Test datasets on $CD8^+$ T cell states and the RNA response in immune cell types were evaluated using the Spearman rank correlation coefficient (SCC).

| Gene | Intercept | Slope |
|---|---|---|
| IL2RA_HUMAN | 1.23 | 0.35 |
| IL2RB_HUMAN | 1.28 | 0.23 |
| IL2RG_HUMAN | 3.97 | 0 |
| STA5A_HUMAN | 5.61 | 0.17 |
| STA5B_HUMAN | 4.79 | 0.13 |

**Table 6: Gene-specific linear models (CPM normalization)**
Intercept and slope for each gene-specific linear model used to estimate protein copy numbers from RNA sequencing data normalized as counts per million (CPM).

| Reagent/Resource | Company | Reference or catalog number |
|---|---|---|
| **Experimental models** | | |
| HEK-Blue™ IL-2 cells | InvivoGen | hkb-il2 |
| HEK-Blue™ CD122/CD132 cells | InvivoGen | hkb-il2bg |
| **Bacterial strains** | | |
| E. coli NEB® 5-alpha High-Efficiency strain | New England Biolabs | C2987H |
| **Cell culture medium and kits** | | |
| ExpiCHO™ Expression System | Gibco | A29133 |
| Nano-Glo® HiBiT Extracellular Detection System | Promega | N2421 |

| | | |
|---|---|---|
| DMEM, high glucose, GlutaMAX™ Supplement, pyruvate | Gibco | 31966021 |
| **Reagents and supplements** | | |
| NuPAGE Protein Mini Gels™, Bis-Tris 4–12%, 1.0–1.5 mm | Invitrogen™ | NP0335BOX |
| NuPAGE™ MOPS SDS Processing Buffer (20X) | Thermo Fisher Scientific | NP0001 |
| 4x Laemmli Sample Buffer | BIO-RAD | 1610747 |
| 2-Mercaptoethanol | Merck | M6250 |
| NZYColour Protein Marker II | NZYtech | MB09003 |
| iBlot™ 3 Transfer Stacks, midi, nitrocellulose | Thermo Fisher Scientific | IB33001 |
| Bovine Serum Albumin | Sigma-Aldrich | A3059 |
| TWEEN® 20 | Sigma-Aldrich | P7949 |
| Anti-HiBiT Monoclonal Antibody | Promega | N7200 |
| Anti-Mouse IgG (whole molecule)–Peroxidase antibody produced in sheep | Sigma | A6782 |
| SuperSignal™ West Pico PLUS Chemiluminescent Substrate | Thermo Fisher Scientific | 34580 |
| Fetal bovine serum (FBS) | Gibco | A5256701 |
| Penicillin-streptomycin (10,000 U/mL) | Gibco | 15140122 |
| Normocin | InvivoGen | ant-nr-1 |
| Puromycin | InvivoGen | ant-pr-1 |
| HEK-Blue™ CLR Selection | InvivoGen | hb-csm |
| HEK-Blue™ Selection | InvivoGen | hb-sel |
| Recombinant human IL-2 | InvivoGen | rcyc-hil2 |

**Table 7: Reagents table**

| Name | Sequence | Annealing Temp. (ºC) |
| --- | --- | --- |
| MD87_Open_pcDNA3.1_Rv | 5’-AAGAGCTGCATCCTATACATGGTGGCGCTAGCCAGCTTGG-3’ | 68 |
| MD88_Open_pcDNA3.1_Fw | 5’-TTTTCAGTCCGGTCACCATCACCACCACCATCATCATTGATAAC-3’ | 70 |
| MD91_IL-2_Out_Fw | 5’-GCAAAAGGCCAGGAACCGTAAAAAGG-3’ | 67 |
| MD92_IL-2_Out_Rv | 5’-CCTTTTTACGGTTCCTGGCCTTTTGC-3’ | 67 |
| MD95_IL-2_S130L_Fw | 5’-CAAAGCATTATACTTACGCTCACTGGTGG-3’ | 65 |
| MD96_IL-2_S130L_Rv | 5’-CCACCAGTGAGCGTAAGTATAATGCTTTG-3’ | 65 |
| MD97_IL-2_S130M_Fw | 5’-CAAAGCATTATAATGACGCTCACTGGTGG-3’ | 65 |
| MD98_IL-2_S130M_Rv | 5’-CCACCAGTGAGCGTCATTATAATGCTTTG-3’ | 66 |
| MD110_HiBit_Fw | 5’-GCTCGTTACTAATAGCGGTGGTGGTAGTGGAGGATCTGTGAGCGGCTGGCGGCTG-3’ | 66 |

**Table 8: PCR Primers**

| Sample | Cc (nM) |
| --- | --- |
| IL2_wt | 69.40 |
| IL2_S130L | 46.87 |
| IL2_S130M | 57.11 |
| IL2_K49R | 10.10 |
| IL2_T123A | 31.28 |
| IL2_N119E | 53.26 |
| Empty Plasmid | 0 |

**Table 9: HiBiT quantifications of IL-2 mutants**

Quantification of HiBiT-tagged wild-type (WT) human IL-2 and point mutants expressed in CHO cell culture supernatants using the Nano-Glo® HiBiT Extracellular Detection System.

### IL-2 signaling model’s ordinary differential equations

$$\begin{gathered}
\frac{dIL}{dt} = K_IL_RA_b \cdot IL_RA + K_IL_RB_b \cdot IL_RB + K_IL_RG_b \cdot IL_RG \quad (1) \\
- K_IL_RA_f \cdot IL \cdot RA - K_IL_RB_f \cdot IL \cdot RB - K_IL_RG_f \cdot IL \cdot RG
\end{gathered}$$

$$\begin{gathered}
\frac{dRA}{dt} = K_IL_RA2_b \cdot IL_RA_RB_RG + K_IL_RA2_b \cdot IL_RA_RB \quad (2) \\
+ K_IL_RA2_b \cdot IL_RA_RG + K_IL_RA_b \cdot IL_RA - K_IL_RA2_f \cdot RA \cdot IL_RB \\
- K_IL_RA2_f \cdot RA \cdot IL_RG - K_IL_RA2_f \cdot RA \cdot IL_RB_RG - K_IL_RA_f \cdot IL \cdot RA
\end{gathered}$$

$$\begin{gathered}
\frac{dRB}{dt} = K_IL_RA_RB_b \cdot IL_RA_RB_RG + K_IL_RA_RB_b \cdot IL_RA_RB \quad (3) \\
+ K_IL_RB2_b \cdot IL_RB_RG + K_IL_RB_b \cdot IL_RB - K_IL_RA_RB_f \cdot RB \cdot IL_RA \\
- K_IL_RA_RB_f \cdot RB \cdot IL_RA_RG - K_IL_RB2_f \cdot RB \cdot IL_RG - K_IL_RB_f \cdot IL \cdot RB
\end{gathered}$$

$$\begin{gathered}
\frac{dRG}{dt} = K_IL_RA_RB_RG_b \cdot IL_RA_RB_RG + K_IL_RB_RG_b \cdot IL_RB_RG \quad (4) \\
+ K_IL_RG2_b \cdot IL_RA_RG + K_IL_RG_b \cdot IL_RG - K_IL_RA_RB_RG_f \cdot RG \cdot IL_RA_RB \\
- K_IL_RB_RG_f \cdot RG \cdot IL_RB - K_IL_RG2_f \cdot RG \cdot IL_RA - K_IL_RG_f \cdot IL \cdot RG
\end{gathered}$$

$$\begin{gathered}
\frac{dIL_RA}{dt} = K_IL_RA_RB_b \cdot IL_RA_RB - K_IL_RA_b \cdot IL_RA + K_IL_RG2_b \cdot IL_RA_RG \quad (5) \\
- K_IL_RA_RB_f \cdot RB \cdot IL_RA + K_IL_RA_f \cdot IL \cdot RA - K_IL_RG2_f \cdot RG \cdot IL_RA
\end{gathered}$$

$$\begin{gathered}
\frac{dIL_RB}{dt} = K_IL_RA2_b \cdot IL_RA_RB + K_IL_RB_RG_b \cdot IL_RB_RG - K_IL_RB_b \cdot IL_RB \quad (6) \\
- K_IL_RA2_f \cdot RA \cdot IL_RB - K_IL_RB_RG_f \cdot RG \cdot IL_RB + K_IL_RB_f \cdot IL \cdot RB
\end{gathered}$$

$$\begin{gathered}
\frac{dIL_RG}{dt} = K_IL_RA2_b \cdot IL_RA_RG + K_IL_RB2_b \cdot IL_RB_RG - K_IL_RG_b \cdot IL_RG \quad (7) \\
- K_IL_RA2_f \cdot RA \cdot IL_RG - K_IL_RB2_f \cdot RB \cdot IL_RG + K_IL_RG_f \cdot IL \cdot RG
\end{gathered}$$

$$\begin{gathered}
\frac{dIL_RA_RB}{dt} = - K_IL_RA2_b \cdot IL_RA_RB + K_IL_RA_RB_RG_b \cdot IL_RA_RB_RG \quad (8) \\
- K_IL_RA_RB_b \cdot IL_RA_RB + K_IL_RA2_f \cdot RA \cdot IL_RB \\
- K_IL_RA_RB_RG_f \cdot RG \cdot IL_RA_RB + K_IL_RA_RB_f \cdot RB \cdot IL_RA
\end{gathered}$$

$$\begin{gathered}
\frac{dIL_RA_RG}{dt} = - K_IL_RA2_b \cdot IL_RA_RG + K_IL_RA_RB_b \cdot IL_RA_RB_RG \quad (9) \\
- K_IL_RG2_b \cdot IL_RA_RG + K_IL_RA2_f \cdot RA \cdot IL_RG \\
- K_IL_RA_RB_f \cdot RB \cdot IL_RA_RG + K_IL_RG2_f \cdot RG \cdot IL_RA
\end{gathered}$$

$$\begin{gathered}
\frac{dIL_RB_RG}{dt} = K_IL_RA2_b \cdot IL_RA_RB_RG - K_IL_RB2_b \cdot IL_RB_RG \quad (10) \\
- K_IL_RB_RG_b \cdot IL_RB_RG - K_IL_RA2_f \cdot RA \cdot IL_RB_RG \\
+ K_IL_RB2_f \cdot RB \cdot IL_RG + K_IL_RB_RG_f \cdot RG \cdot IL_RB
\end{gathered}$$

$$\begin{gathered}
\frac{dIL_RA_RB_RG}{dt} = - K_IL_RA2_b \cdot IL_RA_RB_RG - K_IL_RA_RB_RG_b \cdot IL_RA_RB_RG \quad (11) \\
- K_IL_RA_RB_b \cdot IL_RA_RB_RG + K_IL_RA2_f \cdot RA \cdot IL_RB_RG \\
+ K_IL_RA_RB_RG_f \cdot RG \cdot IL_RA_RB + K_IL_RA_RB_f \cdot RB \cdot IL_RA_RG
\end{gathered}$$

### pSTAT5 quasi-steady state derivation

We begin with a system where signaling-capable IL-2 complexes $(C)$ bind $(K\_STAT5\_f)$ and unbind $(K\_STAT5\_b)$ to STAT5 molecules $(S)$, bound STAT5 unbinds and phosphorylates with rate $(K\_PHOS)$ and phosphorylated STAT5 $\left(S_P\right)$ dephosphorylate at a rate $(K\_DEPHOS)$. This produces a system with 2 ODEs (Supplementary Eq. 12,13) and 2 mass conservation functions $\left(C_0 = C + CS,\ S_0 = S + S_P + CS\right)$.

$$\frac{dS_P}{dt} = K\_PHOS \cdot CS - K\_DEPHOS \cdot S_P \tag{12}$$

$$\frac{dCS}{dt} = K\_STAT5\_f \cdot C \cdot S - (K\_STAT5\_b + K\_PHOS) \cdot CS \tag{13}$$

By considering supplementary equation 12 in the steady state we get the expression $CS = \frac{K\_DEPHOS}{K\_PHOS} S_P$. By substituting the expression above and the 2 mass conservation functions in the steady state expression of supplementary equation 13 we get the following formula (Supplementary Eq. 14).

$$\begin{aligned} K\_STAT5\_f \cdot \left(C_0 - \frac{K\_DEPHOS}{K\_PHOS} S_P\right) \cdot \left(S_0 - S_P - \frac{K\_DEPHOS}{K\_PHOS} S_P\right) \\ - (K\_STAT5\_b + K\_PHOS) \cdot \frac{K\_DEPHOS}{K\_PHOS} S_P = 0 \end{aligned} \tag{14}$$

By isolating $S_P$ we get the final expression for pSTAT5 at the steady state, given a certain amount of signaling-capable IL-2 complexes used in our IL-2 signaling model $\left(C_0 \simeq IL\_RB\_RG + IL\_RA\_RB\_RG\right)$ (Supplementary Eq. 15-18).

$$S_P = \frac{-b \pm \sqrt{b^2 - 4ac}}{2a} \tag{15}$$

$$a = \frac{K\_STAT5\_f \cdot K\_DEPHOS}{K\_PHOS} \left(1 + \frac{K\_DEPHOS}{K\_PHOS}\right) \tag{16}$$

$$b = K\_STAT5\_f \cdot C_0 + \frac{K\_DEPHOS}{K\_PHOS} \left(K\_STAT5\_f \left(C_0 + S_0\right) + (K\_STAT5\_b + K\_PHOS)\right) \tag{17}$$

$$c = K\_STAT5\_f \cdot C_0 \cdot S_0 \tag{18}$$
